# Viral disruption of MOV10-LINE-1 complexes leads to MDA5 activation during hepatitis D virus infection

**DOI:** 10.64898/2026.12.30.777548

**Authors:** Julia Steinberg, Natália G. Sampaio, Niklas Rickert, Paul J. Hertzog, Hiroki Kato, Stephanie Jung

**Author notes:** to whom correspondence should be addressed: Stephanie Jung, Institute of Cardiovascular Immunology, University Hospital Bonn, University of Bonn, Venusberg-Campus 1, 53127 Bonn, Germany.

## Abstract

Hepatitis D virus (HDV) infection affects more than twelve million people worldwide, frequently causing a profound interferon induction and the most severe form of viral hepatitis. Although melanoma differentiation-associated protein 5 (MDA5) is known to be the key sensor of innate immunity in HDV infection, the exact nature of its activating ligand has remained unclear. Here, we combined complementary RNA-protein interaction approaches to identify HDV-induced RNA ligands for MDA5. We found that endogenous LINE-1 RNA, rather than viral RNA, is the major immune-activating RNA species and triggers interferon-stimulated gene expression in HDV infection. Mechanistically, we show that during HDV infection, hepatitis D antigen (HDAg) directly interacts with the RNA helicase MOV10, thereby disrupting the otherwise efficient sequestration of LINE-1 RNA. As a consequence, LINE-1 RNA becomes accessible to cytoplasmic MDA5, resulting in innate immune activation. Notably, HDV genomic and antigenomic RNAs do not bind MDA5 despite being present in the same cellular compartment. Together, our findings show that endogenous LINE-1 RNA activates MDA5 during viral infection, not through increased abundance but through viral protein-mediated disruption of MOV10-dependent sequestration.

## Introduction

Hepatitis D virus (HDV) infection affects at least twelve million people worldwide and frequently leads to the most severe form of viral hepatitis with liver cirrhosis, liver failure or hepatocellular carcinoma ^1, 2^. Despite chronic hepatitis D being such a severe global health problem, current treatment modalities are solely based on interferon α (IFN-α) and the recently approved entry inhibitor Bulevirtide, with the HDV assembly inhibitor Lonafarnib showing promising results in clinical trials. While these therapies prevent disease progression, they cannot achieve a functional cure, as they do not adequately solve the issues of cell-division dependent HDV spread or IFN resistant HDV persistence in quiescent cells ^3^. To enable the development of better treatment modalities, we need a better understanding of the interaction between HDV and the human host, in particular of the HDV-induced cytokine secretion and immunopathogenesis ^4, 5, 6^.

In virological terms, HDV stands in a special position, as it requires Hepatitis B virus (HBV) envelope proteins for virion formation and therefore only occurs as a satellite virus of HBV under natural conditions. The 1.7 kb long circular negative-strand RNA genome of HDV itself only encodes for two isoforms of the nucleoprotein hepatitis D antigen (HDAg), and replicates in the nucleus under formation of the circular and positive-stranded HDV antigenome. This is facilitated by HDAg-dependent redirection of essential host factors such as cellular RNA polymerase II, adenosine deaminase acting on RNA 1 (ADAR1), and Moloney leukemia virus 10 (MOV10) ^7, 8, 9, 10^. As a result of viral replication, newly formed and HDAg-encapsulated HDV genomes are exported to the cytoplasm ^4^. A further consequence of viral replication is interferon production and innate immune activation with an atypically delayed onset after day four ^6, 11, 12^.

The innate immune system is equipped with various pattern recognition receptors (PRRs), which specifically detect distinct classes of danger signals like pathogen-associated molecular patterns (PAMPs), indicating a viral infection ^13^. This ultimately leads to cytokine release, expression of interferon-stimulated genes (ISGs) and killing of virus-infected cells. Consequently, immune activation must be tightly regulated, which is achieved by post-transcriptional modifications of RNA, sequestration of potential RNA-PAMPs via cellular or viral proteins and by compartmentalization. The family of RIG-I-like receptors (RLRs), which includes the retinoic acid-inducible gene I (RIG-I), Laboratory of Genetics and Physiology 2 (LGP2) and the melanoma differentiation-associated protein 5 (MDA5), is specialized in the immune recognition of cytoplasmic double-stranded RNA (dsRNA) as a hallmark of viral infection ^14, 15^. They detect overlapping and controversially discussed subsets of RNA ligands and thus react accordingly to diverse viral infections. Originally considered as sensors for RNA of pathogenic origin, more recent publications report PRR specificity for endogenous RNA that becomes modified or made more accessible as a result of infection ^13, 16, 17, 18^. For MDA5, which detects longer and more complex RNA structures compared to RIG-I, activation by endogenous Alu retroelements is reported when Alu cannot be sufficiently edited due to impairment of ADAR1 activity by autoimmunity or infection ^16, 19, 20, 21, 22, 23^.

Recent reports have identified MDA5 as the HDV-detecting receptor, inducing an IFN-response to HDV infection and replication in both the murine and human systems ^11, 12, 24^. However, until now it has been unclear which RNA acts as a ligand for MDA5, whether it is of cellular or viral origin, and how this RNA becomes immunostimulatory. Using complementary RNA-protein interaction approaches, including MDA5 iCLIP and RNase protection assays ^16, 19^, we show that, in contrast to previous reports connecting unedited Alu RNA to MDA5 sensing in other viral infections, MDA5 activation during HDV infection relies on endogenous LINE-1 RNA as the primary ligand. We further uncover a distinct mechanism by which viral perturbation of an RNA-protein complex disrupts LINE-1 sequestration, rendering endogenous RNA accessible to innate immune sensing independent of increased expression or impaired editing. Together, these results provide mechanistic insights into how a viral infection disrupts RNA self-tolerance by altering RNA-protein complex integrity, thereby converting endogenous RNA into an innate immune ligand.

## Materials and Methods

### Antibodies & Reagents

All antibodies and reagents used in this study are listed in Supplementary Table S1.

### Cell culture

Huh7 and HepG2 derived cell lines were cultivated in DMEM all-round consisting of DMEM supplemented with 10 % FCS, 100 Units/ml Penicillin and 100 µg/ml Streptomycin, 1 x non-essential amino acids and 1 mM Sodium pyruvate. HepG2/NTCP-MDA5, Huh7/HDV and HepG2/HDV cell lines, established in this work, were selected with 5 µg/ml Puromycin, while Huh7.5/NTCP cells were additionally selected with 5 µg/ml Blasticidin. All cell lines used in this study are listed in Supplementary Table S2.

### Cloning of plasmids and establishment of stable cell lines

Stable cell lines were generated using the PiggyBac system as described in the Supplementary Methods.

### HDV Production and quantification

HDV was produced and quantified as described in the supplementary methods.

### HDV Infection

Cells were seeded and differentiated for two days in 2.5 % DMSO containing DMEM all-round once they reached confluence. Infection was carried out using an MOI 15 of HDV in infection medium, consisting of DMEM all-round, 2.5 % DMSO and 4 % PEG6000 (#11095345, AnayltiChem, Duisburg, GER). 24 h post inoculation, cells were washed three times with PBS and cultivated in 2.5 % DMSO containing DMEM all-round.

### RNA Isolation and qRT-PCR

RNA isolation and qRT-PCR was performed as described in the supplementary methods.

### Transfection and knockdown

Transfection of protein coding plasmids was performed using PEI (#24765-1, Polysciences, Warringtion, PA, USA) in a 1:2 (w/w) ratio for Huh7 derived cell lines and Fugene HD (#E2311, Promega, Madison, WI, USA) in a 1:3 (w/w) ratio for HepG2 derived cell lines.

For MDA5 knockdown, 60 nM siRNA targeting MDA5 or control siRNA were transfected using RNAiMax (#13778075, Thermo Fisher) according to manufacturer’s instructions. For LINE-1 knockdown experiments, 100 nM siRNA targeting LINE-1 (siL1-2 ^25^, sequence: 5’-GGA AGA UCU ACC AAG CCA ATT -3’) or pCMV-MIR128 were transfected with respective controls using a 1:4 (w/w) ratio of PEI.

If not indicated otherwise, cells were harvested 48 h.p.t. and subjected to downstream analysis.

### Immunofluorescence staining and Western Blotting

Immunofluorescence staining of HDV infected cells was performed as described elsewhere ^26^ using the anti-HDAg pan-genotypic antibody in 1:100 dilution, paired with the secondary antibody anti-mouse Alexa Fluor 594 and DAPI, both in 1:1000 dilution. Images were taken with the Keyence BZ-X810 and analyzed using the manufacturer’s software.

Western Blot analysis was performed using 4-20 % SDS PAGE gels for protein separation and indicated antibodies for staining over night at 4 °C. All antibody concentrations were used according to the manufacturer’s recommendations. If the antibody was not HRP conjugated, an incubation with a secondary HRP conjugated antibody was performed for 1 h at RT prior to image acquisition.

### Cell Fractionation

Fractionation of cells to cytoplasmic and nuclear fraction was performed as described^27^. In brief, harvested cells were washed twice with PBS and incubated with hypotonic buffer (20 mM Tris/HCl (pH7.4), 10 mM KCl, 2 mM MgCl_2_, 1 mM EGTA, 0.5 mM DTT, 0.5 mM PMSF) for 3 min on ice. NP-40 was added to a final concentration of 0.1 %, followed by another 3 min on ice. Cells were centrifuged at 1,000 x g for 5 min to separate cytoplasmic and nuclear fraction. The soluble cytoplasmic fraction was transferred to a new tube and centrifuged again at 15,000 x g for 3 min to remove remaining debris. The nuclear fraction containing pellet was washed with hypotonic buffer, supplemented with 150 mM KCl and 0.3 % NP-40, and subsequently lysed in RIPA buffer. The nuclear fraction was separated from insoluble particles by centrifugation at 2,000 x g for 3 min.

Efficacy of fractionation was validated by Western Blot targeting GAPDH (cytoplasmic), Histone H2A.X and Lamin A/C (nuclear) proteins. On RNA level, RNU2-1 was used a nuclear and GAPDH as cytoplasmic marker.

### Protection Assay

The RNase A Protection Assay for MDA5 and HDAg was adapted from ^19^. Indicated cells were harvested and subjected to cell fractionation. Crude cytoplasmic fraction was mixed with MDA5 binding buffer (20 mM HEPES pH 7.5, 50 mM NaCl, 2 mM MgCl_2_, 2 mM DTT) in a 1:3 ratio and incubated for 10 Min at RT. Subsequently, 2 ng/µl RNase A (#R6513, Merck) was added and incubated at RT for 5 min. The reaction was stopped by Trizol addition. Samples were subjected to RNA extraction followed by qRT-PCR.

### ADAR1 editing analysis

To assess ADAR1 editing activity, a SRP9 fragment containing the position chr1:225786911 (GRCh38) was amplified using the Q5 High-Fidelity 2X Master Mix (M0492S, NEB) according to manufacturer’s instruction and described primers ^28^. PCR products were purified and resulting DNA was analyzed by Sanger Sequencing at MicroSynth Seqlab (Balgach, SUI) using the forward PCR primer. Peak heights were analyzed using SnapGene Viewer 5.3 (www.snap-gene.com) and editing frequency was calculated by comparison of A and G peak heights with the formula (A/(A+G))·100.

### Endogenous protein targeting immunoprecipitation

Cell pellets were lysed by incubation in IP buffer (50 mM Tris/HCl pH8.0, 150 mM NaCl, 1% NP-40, 5 U/ml RNase Inhibitor, 1x Halt Protease Inhibitor) for 30 min on ice. Cell debris was removed by centrifugation, an input sample was taken, and 5 µg hMOV10 antibody was added. Antibody binding was allowed over night at 4 °C under constant rotation. 0.7 mg Protein G Dynabeads (#10-004-D, Thermo Fisher) were washed twice with IP buffer, added to the lysate and incubated for 3 h at 4 °C under constant rotation. Beads were washed three times with IP buffer using a magnet to separate the beads. Beads were treated with 40 µg Proteinase K (#25530049, Thermo Fisher) and 5 U DNase I in Proteinase K buffer (10 mM Tris/HCl pH8.0, 50 mM NaCl, 5 mM EDTA, 0.5 % SDS) for 5 min at 37 °C followed by 15 min at 50 °C. RNA containing supernatant was purified using Phase Lock tubes while input samples were subjected to Trizol based RNA isolation, followed by qRT-PCR. Data was analyzed by first calculating the relative amount of Input and IP RNA using the formula 2^(40-CT). IP RNA was then set in relation to Input RNA and prior to normalization to the control IP.

### Flag-tagged protein targeting pulldown

Cells transfected with indicated Flag-tagged plasmids were lysed in IP buffer for 30 min on ice. Lysates were cleared by centrifugation, Input RNA or Western Blot samples were taken and Flag targeting magnetic beads were added. For combined RNA and protein pulldown experiments, either 40 µl Anti-Flag M2 magnetic beads (#M8823, Merck) or 30 µl Anti-Flag Magnetic Beads (#HY-K0207, MedChemExpress) were used while for protein pulldowns 60 µl Pierce™ Anti-DYKDDDDK Magnetic Agarose (#A36797, Thermo Fisher) was used per sample. Epitope binding was allowed over night at 4 °C under constant rotation. Beads were then washed five times with IP buffer supplemented with 300 mM NaCl. Proteins were released by addition of SDS loading buffer and RNA was released either by Proteinase K treatment or by addition of Trizol. Data was analyzed firstly calculating the relative amount of Input and IP RNA using the formula 2^(40-CT). Results were then set in relation to Input RNA, prior to normalization to the control IP. For MOV10 domain IPs, intensities of Western Blot bands were measured with the GelQuant.NET Software (provided by biochemlabsolutions.com). Protein binding was calculated by subtraction of background intensities and division by the Input intensities, followed by normalization to the full length MOV10 recovery.

### Mass spectrometry analysis

Flag-targeting pulldown of HDAg transfected cells was carried out as described above. After the final wash step, two additional washes were done with TBS. Proteins were eluted from the beads by addition of sample buffer (2 % SDS, 10 % glycerol, 0.625 M Tris/HCl pH6.8) and heating to 95 °C for 5 min. Proteins were concentrated and subjected to LC/MS analysis, performed by the Core Facility Analytical Proteomics of the University Bonn.

### Flag-pulldown with nucleic acid degradation

To discriminate protein-protein interactions (PPI) from RNA mediated PPI, Flag-targeting pulldowns were combined with a Benzonase treatment. The pulldown protocol described above was modified to only four wash steps after bead binding with High Salt IP buffer without RNase Inhibitor. Beads of one individual sample were then split to three tubes. One tube was left in IP buffer, while buffer of the second and third tube was exchanged to Benzonase buffer (50 mM Tris/HCl pH8.0, 20 mM NaCl, 2 mM MgCl_2_, 1% NP-40). 100 U Benzonase (#70746, Merck) were added to the third tube followed by incubation of all tubes for 30 min at 37 °C. All samples were washed another three times to ensure removal of digestion products. Beads were resuspended in SDS loading dye prior to Western Blotting.

### dsRNA targeting immunoprecipitation

Immunoprecipitation of dsRNA was carried out according to the protocol described ^29^. In brief, 5 µg J2 antibody were coupled to 100 µl Protein G Beads at room temperature for 1 h, washed with NET-2 buffer (50 mM Tris/HCl (pH 7.4), 150 mM NaCl, 1 mM MgCl_2_, 0.5% NP-40) and added to cell lysates. Further 10 U DNase I and 10 mM MgCl_2_ were added, followed by rotating incubation for 3 h at 4 °C. Beads were washed two times with High Salt buffer (50 mM Tris/HCl (pH 7.4), 1 M NaCl, 1 mM EDTA, 1% NP-40, 0.5 % DOC, 0.1 % SDS) and three times with NET-2 buffer. Beads were resuspended in SDS loading dye and used for Western Blotting. Intensities of Western Blot bands were measured with the GelQuant.NET Software (provided by biochemlabsolutions.com). Protein binding was calculated by subtraction of background intensities and division by the Input intensities, followed by normalization to mock infected samples.

### MDA5 iCLIP

MDA5 iCLIP was performed as described in ^16^. In brief, HDV or mock infected HepG2/NTCP cells were UV-crosslinked using 150 mJ/cm^2^ in a UVP Crosslinker CL-1000 (Analytik Jena, GER) and lysed in lysis buffer. Lysates were cleared by centrifugation and 25.4 mg protein/sample were used for MDA5 immunoprecipitation.

After limited RNase A (#70194Y, Affymetrix, Santa Clara, CA, USA) digest, Anti-MDA5 mAb 16, covalently bound to Dynabeads (#14311D, Thermo Fisher), was added to the samples for 2 h at 4 °C with rotation. After retaining 1 % of sample for Input RNA, beads were washed and bound complexes were detached using Urea cracking buffer. Secondary immunoprecipitation was performed with anti-MDA5 mAb 22 coupled to Protein G Dynabeads for 2 h at 4 °C. RNA in samples was first 3’end dephosphorylated and then 3’ ends were ligated to iCLIP 3’ linker (Trilink, O-30050-03) using T4 RNA Ligase I (#M0437M, NEB), followed by Proteinase K treatment and RNA extraction. RNA was reverse transcribed, circularized and cDNA library was amplified as described in ^16^. Samples were equalized to 4 nM and Input and IP samples were combined in a 1:10 ratio prior to sequencing on Illumina NextSeq 2000.

### iCLIP data analysis

Data processing and read mapping of iCLIP NGS data was performed following the instructions described in ^16^ using a combined human and HDV genome ^30, 31, 32^. Genomic context of mapped Input and IP reads was analyzed using the Picard function CollectRnaSeqMetrics (http://broadinstitute.github.io/picard/) program (v.3.4.0). For downstream analysis of mapped reads, the command featurecount ^33^ of the Subread tool (version 2.1.1) was used to identify repetitive sequence occurrence using the RepeatMasker database ^34^ in Input samples. For IP samples, the PureCLIP peak-calling algorithm ^34^ was used as described ^16^. Identified crosslinks were subjected to analysis of repetitive sequences using featurecount.

### Statistics

Data was analyzed using GraphPad Prism Version 10 (GraphPad Software, LLC). If not indicated otherwise, mean ± SD is plotted and number of biological and technical replicates is indicated for each graph. Normality was tested by Shapiro-Wilk Test and subsequent parametric or non-parametric test was chosen according to the objective to compare two or more treatment groups. The specific test used is indicated in each figure legend. The level of statistical significance is denoted by asterisks (*p < .05; **p < .01; ***p < .001; ****p < .0001).

## Results

### MDA5 binds endogenous LINE-1 and Alu RNA but not HDV RNA

To unambiguously identify the RNA ligands sensed by MDA5 during HDV infection, we performed an MDA5-iCLIP assay in HepG2/NTCP cells on day five post HDV infection as described ^16^. In this iCLIP protocol, MDA5 and bound RNA were UV-crosslinked prior to limited RNase A digestion and MDA5 immunoprecipitation, to exclusively obtain MDA5-bound RNA for sequencing. Strikingly, we observed a strong decrease of HDV-specific reads in the MDA5-bound samples compared to the unpurified input samples (Fig. 1A). Instead we found both intergenic and intronic bases to be enriched in the iCLIP samples. Both contain numerous repetitive RNA elements, several of which have already been proposed as potential RLR ligands. Consequently, we limited our analysis to repetitive intergenic and intronic sequences and found that LINE-1 RNA derived sequences were most prominently enriched by iCLIP, followed by Alu derived sequences (Fig. 1B). As we did not observe a clear difference in LINE-1 or Alu binding between infected and non-infected cells due to the low infection efficacy of HDV (Supplementary Fig. 1A-C), we established a HepG2-based cell line perpetually replicating HDV (termed HepG2/HDV) (Supplementary Fig. 1D). These cells exhibited strongly increased IFN-β, IFIT1 and CXCL10 mRNA levels compared to the parental cell line, whose MDA5-dependency we verified by small-interfering RNA (siRNA)-mediated MDA5 knockdown (Fig. 1C, D, Supplementary Fig. 1E). To investigate MDA5 binding of LINE-1 and Alu in HDV-replicating HepG2/HDV cells compared to control cells, we performed transfections of Flag-tagged MDA5 followed by Flag-specific immunoprecipitations (IPs) and qRT-PCR (Fig. 1E, Supplementary Fig. 1F,G). For quantification, we chose to target a consensus Alu-sequence and three different LINE-1 segments, derived from a consensus sequence of L1HS and L1PA2-6 as described ^35, 36^. Notably, all three LINE-1 segments, and to a lesser extent Alu, were markedly enriched. We further tested for different regions of the HDV genome and confirmed the depletion of HDV related sequences (Fig. 1F). Together, these data demonstrate that during HDV infection, MDA5 preferentially associates with endogenous repetitive RNAs, particularly LINE-1 elements, rather than HDV-derived RNA during infection.

**Figure 1.**
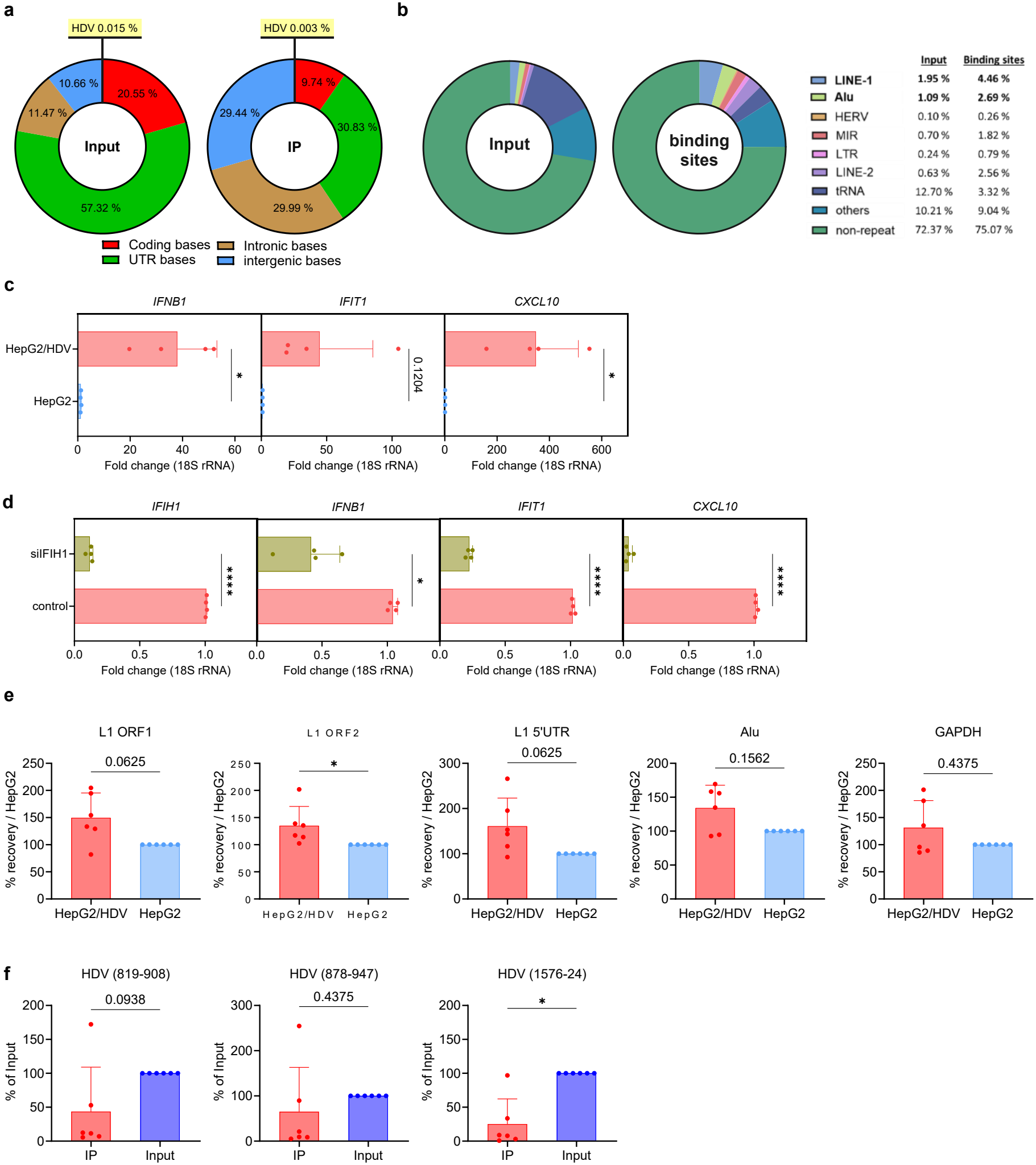
MDA5 associates with endogenous LINE-1 and Alu but not viral RNA in HDV infection. (a-b) HDV-infected HepG2/NTCP cells were subjected to MDA5 iCLIP. Total mapped reads were used to identify base content (a) or repetitive sequence occurrence (b). Repeats within binding sites in (b) were calculated in relation to the identified crosslinks. Percentages depict mean of three infections. (c-d) HepG2 or HepG2/HDV cells were assessed for ISG induction in untreated condition (c) or after transfecting MDA5 or non-targeting siRNA (d) by qRT-PCR (mean ±SD (n= 4, 2-3 technical replicates each)). (e-f) HepG2/HDV or HepG2 cells were transfected with Flag-tagged MDA5 and subjected to pulldown. qRT-PCR was carried out for the indicated RNAs, relative amounts (formula 2^(40-CT)) were calculated and first set in relation to the Input followed by normalization to HepG2 (e). In (f), percentage of Input was calculated as relative amount IP normalized to relative amount in Input. Numbers in parentheses refer to the nucleotide position on the reference genome. Data is shown as mean ±SD (n= 6, with total 15 replicates). *p ≤ 0.05 ****p ≤ 0.0001 (Wilcoxon or paired t-test for (c-f)).

### HDV replication promotes cytoplasmic MDA5-dependent protection of endogenous retroelement RNA

To assess whether the RNAs identified by iCLIP are functionally engaged by MDA5 in intact cells, we adapted a previously established RNase A protection assay^19^ to preserve cellular compartmentalization and protein-mediated RNA sequestration. The assay is based on the principle that ligand binding facilitates the formation of MDA5 filaments, thereby shielding the MDA5-protected RNA from degradation. In contrast to the original protocol, we did not add recombinant MDA5 to the reaction but relied on endogenous MDA5 expression. We further separated the crude cytoplasmic fraction from the nuclear fraction and subjected it to limited RNase digestion instead of isolated RNA. This way we ensured that only cytoplasmic RNA species, actually accessible to the cytoplasmic receptor MDA5, were detected and that encapsidation of potential MDA5 ligands by cellular or viral proteins as well as RNA structures affecting MDA5 binding was preserved. Addressing the issue of low HDV infectivity and to ensure MDA5 specificity, we performed this assay in a newly established Huh7-based cell line that continuously replicates HDV and has inherently low MDA5 expression (Huh7/HDV). Following transfection of a MDA5 or GFP-expressing control plasmid, we observed that LINE-1 and Alu RNA derived sequences were protected from RNase digestion by MDA5 expression and thus significantly enriched in qRT-PCR (Fig. 2A). Remarkably, we did not detect any enrichment of HDV RNA. To further ensure MDA5 specificity of ligand binding, we continued with Huh7.5/NTCP cells, which do not express MDA5, and stable MDA5-transduced Huh7.5/NTCP cells (Fig. 2B). We infected these cells with HDV and observed an MDA5-dependent enrichment of LINE-1 and Alu RNA, whereas viral RNA was again not protected by MDA5. Notably, the enrichment was more pronounced on day six post infection (p.i.). To investigate RNA ligand protection by MDA5 in direct relation to HDV infection and in a fully immune competent setting, we next subjected HDV-infected HepG2/NTCP-MDA5 cells, which stably overexpress MDA5 at a low level, to the RNase Protection Assay (Fig. 2C, D). We observed significantly increased MDA5-protected LINE-1 and Alu-RNA levels in HDV-infected compared to mock infected cells, again specifically on day six p.i. (Fig. 2C), notably correlating with the onset of ISG response (Supplementary Fig. 2A). We also assessed the relative abundance of HDV RNA compared to the input sample, and observed an almost complete digestion of HDV RNA (Fig. 2D). This raised the question of whether HDV RNA might not be accessible to the cytoplasmic receptor MDA5 due to its intracellular localization, as HDV replication takes place in the nucleus. Consequently, we assessed HepG2/NTCP-MDA5 cells from day 1-8 p.i. for localization of the HDV genome, antigenome and mRNA by fractionation and species-specific qPCR protocols (Supplementary Fig. 2B-D). We observed HDAg mRNA to be highly present in the cytoplasm and nucleus early on after infection, resulting in an increase in HDAg protein expression (Supplementary Fig. 2D, E). In addition, HDV antigenomic and genomic RNA was enriched from day six p.i., which correlated with the increase in ISG expression (Supplementary Fig. 2A, D). Although HDV genomic and antigenomic RNAs were present in the cytoplasmic compartment and thus potentially accessible to MDA5, they were neither detectably bound nor protected by MDA5 across multiple experimental approaches (Fig. 1, 2). Together, we conclude that MDA5 activation during HDV infection is uncoupled from direct sensing of viral RNA, but instead coincides with selective cytoplasmic protection of endogenous retroelement RNA, particularly LINE-1.

**Figure 2.**
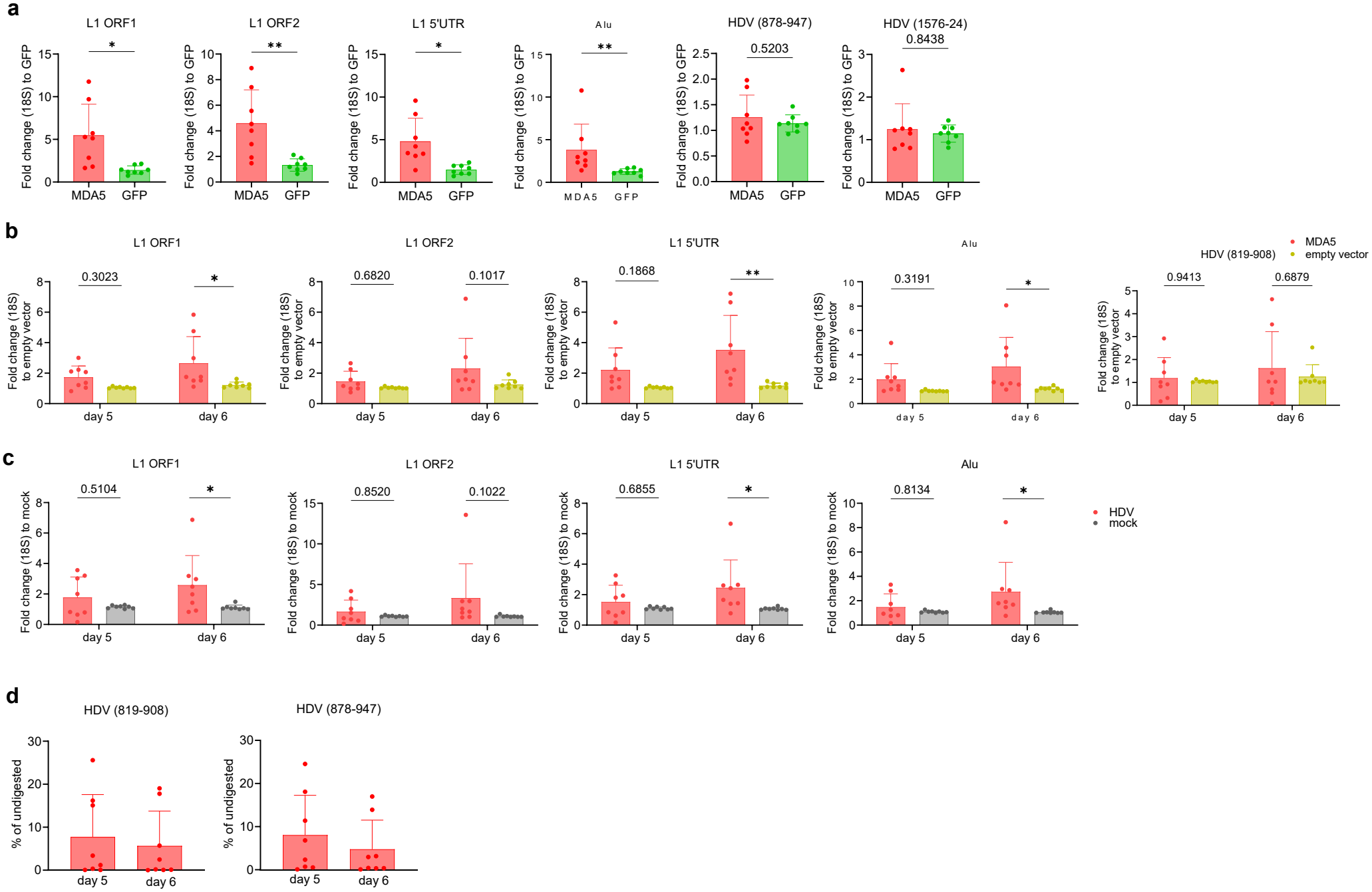
HDV replication selectively promotes cytoplasmic MDA5-dependent protection of endogenous LINE-1 and Alu RNA. (a) Huh7/HDV cells were transfected with indicated plasmids and subjected to the RNase Protection Assay. qRT-PCR for two different HDV regions (numbers equal position on the reference HDV sequence) or Alu and LINE-1 segments were carried out. Data is shown as mean fold change to GFP ±SD (n= 8, 3 technical replicates each). (b) Huh7.5/NTCP cells (MDA5 vs. empty vector) were infected with HDV and subjected to RNase Protection Assay as in (a) on the indicated days p.i. (n=8, 2-3 technical replicates each). (c-d) HDV- or mock infected HepG2/NTCP MDA5 cells were subjected to the RNase Protection Assay and qRT-PCR as in (a) on the indicated days p.i. For (d), percentage of Input RNA was calculated. Data is shown as mean ±SD (n= 8, technical duplicates each). Statistical analysis for (a) was performed with Wilcoxon or t-Test and for (b-c) with Two-Way ANOVA followed by Šídák’s multiple comparisons test. *p ≤ 0.05 **p ≤ 0.01.

### HDAg targets the LINE-1-inhibitory factor MOV10 in the cytoplasm

We next sought to identify cellular factors controlling LINE-1 RNA accessibility that are perturbed during HDV infection and could thereby influence endogenous RNA sensing. Notably, increased LINE-1 RNA abundance could not account for this effect, prompting us to examine interactions between viral and host regulatory proteins (Fig. 1A, Supplementary Fig. 1A). We therefore focused on HDAg, the only viral protein encoded by HDV, as a potential mediator of altered endogenous RNA accessibility during infection.

To first investigate whether HDAg directly binds to LINE-1 or Alu RNA, we performed immunoprecipitation experiments in cells transfected with plasmids coding for the Flag-tagged small (S-) or large (L-) isoforms of the HDAg protein. Analyzing RNA-pulldown efficacy by qPCR, we observed a strong enrichment of HDV-RNA as the major HDAg binding partner in HepG2/HDV cells (Fig. 3A, Supplementary Fig. 3A). Enrichment of LINE-1 and Alu RNA was considerably lower in HepG2/HDV and HepG2/NTCP cells and equal to the enrichment of GAPDH mRNA by HDAg-IP (Fig. 3B). We concluded that while HDAg can bind to LINE-1 and Alu, it primarily binds to HDV-RNA, thereby effectively shielding the viral genome from MDA5 recognition.

**Figure 3.**
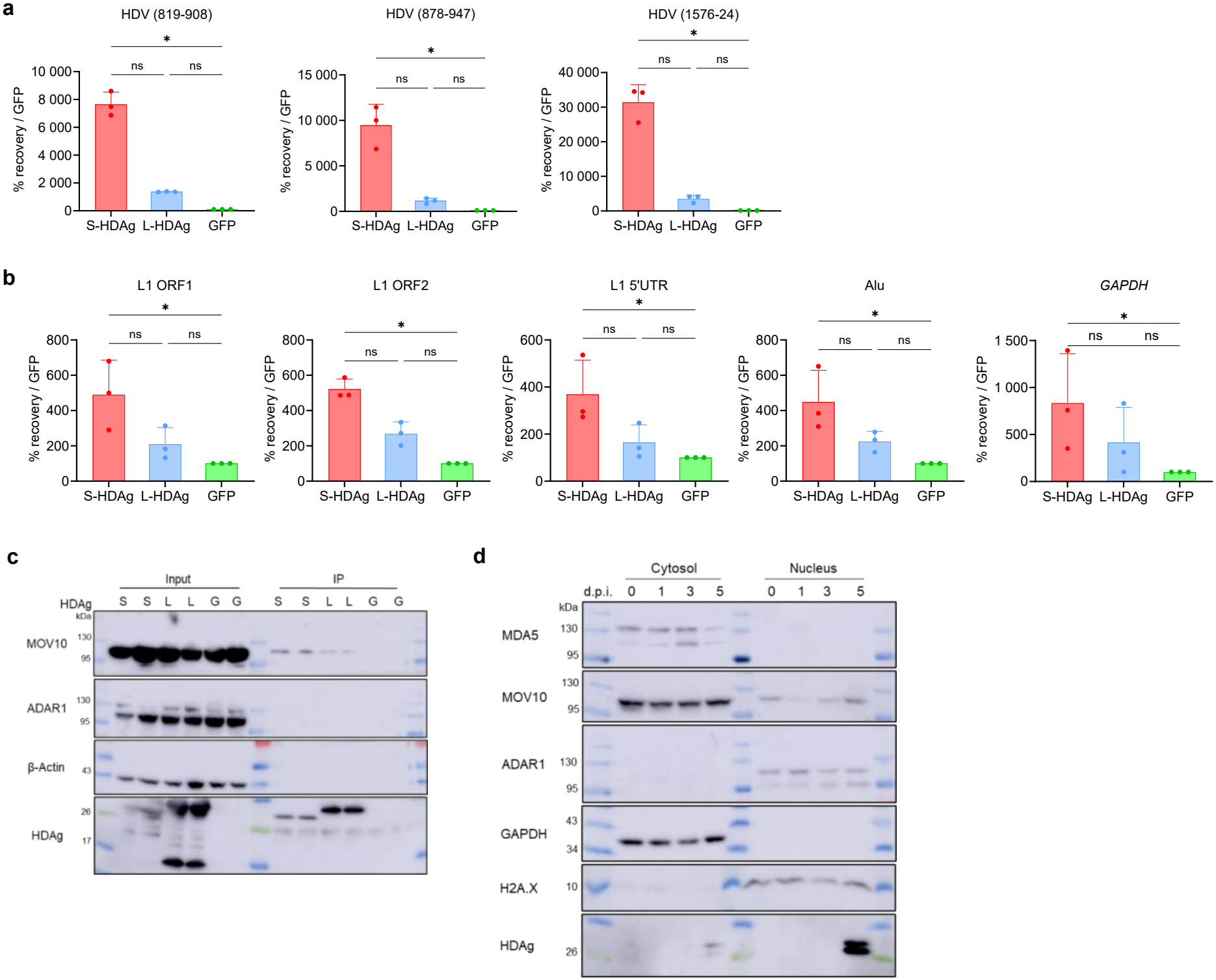
HDAg associates with the LINE-1-restricting factor MOV10 in the cytoplasm. (a-b) HepG2/HDV cells were transfected with Flag-HDAg (S- or L- isoform) or Flag-GFP constructs and subjected to pulldown using Flag-Beads. Analysis of HDAg bound HDV RNA (a) or endogenous RNA (b) was performed by qRT-PCR. Numbers in parentheses indicated nucleotide position on the reference genome. Data is depicted as mean ±SD (n=3, in technical duplicates) and statistical analysis was performed with Friedman test followed by Dunn’s multiple comparison. *p ≤ 0.05 (c) HepG2/NTCP cells were used for Flag-pulldown followed by Western Blot for indicated proteins confirming interaction. S and L indicate the respective HDAg isoforms while G denotes GFP. (d) HepG2/NTCP MDA5 cells were subjected to fractionation on indicated days post infection (d.p.i.) with HDV. Western Blot analysis of localization of indicated proteins was carried out. For all Western Blots, one representative cropped Blot is shown.

To clarify the effect of HDAg overexpression alone in the absence of HDV genomes on LINE-1 RNA accessibility, we performed an HDAg plasmid transfection and RNase A protection assay in MDA5-deficient Huh7.5 cells, and observed pronounced protection of LINE-1 RNA from RNase digestion (Supplementary Fig. 3B). Thus, high levels of HDAg in the overexpression setting, which are not engaged in binding HDV RNA, are sufficient to mediate MDA5-independent protection of LINE-1 RNA from RNase A digestion. By contrast, HDV infection of Huh7.5 cells resulted in reduced RNase protection of LINE-1 RNA relative to uninfected controls (Supplementary Fig. 3C). Thus, HDAg expressed in the context of infection is not sufficient to mediate LINE-1 RNA shielding in the absence of MDA5, and direct RNA protection by HDAg is observed only at HDAg levels exceeding those achieved during infection (Supplementary Fig. 3D).

Our observations suggested that increased accessibility of endogenous retroelements during HDV infection is indirectly mediated by HDAg, likely through perturbation of cellular regulatory proteins, rather than direct RNA binding. To address this question, we performed a mass spectrometry screening for HDAg-interacting proteins in HDAg transfected cells and detected an interaction between HDAg and MOV10, which we verified in Western Blot (Fig. 3C). Of note, MOV10 was previously described as an HDV-interacting host factor and as a LINE-1 sequestering protein ^8, 37, 38, 39, 40^. Therefore, and because LINE-1 was the top hit in iCLIP and enriched in MDA5 pulldown (Fig. 1), we considered an HDV-dependent impairment of MOV10/LINE-1 interaction as a highly plausible mechanism for MDA5 activation. We further detected a significantly weaker HDAg-ADAR1 interaction in mass spectrometry which we however could not verify in Western Blot (Fig. 3C). As we further did not observe an impairment of Alu editing in infected cells (Supplementary Fig. 3E), we focused subsequent analyses on LINE-1 as the predominant HDV-associated MDA5 ligand.

To test whether the intercellular localization of RNA-binding proteins was altered as a result of HDV protein expression or replication, we performed cell fractionation at different days post infection (Fig. 3D). Cytoplasmic accumulation of HDAg started between day three and five, correlating with the onset of the ISG response (compare Supplementary Fig. 2A). MOV10 was predominantly found in the cytoplasm as well, arguing for the detected protein interaction to disturb LINE-1 RNA sequestration in the vicinity of cytoplasmic localized MDA5. These findings identify MOV10 as a central mechanistic link between HDV infection and increased accessibility of LINE-1 RNA to cytoplasmic MDA5.

### Endogenous LINE-1 RNA drives the interferon response during HDV replication

To directly investigate whether endogenous LINE-1 RNA drives interferon induction during HDV replication, we next assessed the consequences of reducing LINE-1 RNA levels. Initially, we transfected the previously described LINE-1-targeting miR128 encoded on a plasmid vector into the highly ISG expressing HepG2/HDV cells ^41^ (Supplementary Fig. 4A, B). miRNA-dependent knockdown led to a significant reduction in all three LINE-1 segments tested and remarkably, to a significant reduction in IFNB1 and IFIT1 mRNA levels. To confirm the LINE-1-dependent ISG induction in a more direct manner, we directly targeted LINE-1 RNAs by transfecting siRNA siL1-2 ^25^. Again, we observed a significant reduction of mainly IFNB1 and IFIT1, but also CXCL10 mRNA in response to the decline in LINE-1 RNA levels (Fig. 4A, B). We further showed the importance of LINE-1 for the HDV-induced ISG response by transfecting siL1-2 in HDV-infected HepG2/NTCP-MDA5 cells, which lead to enhanced degradation of LINE-1 RNA and significantly reduced ISG levels (Fig. 4C-E). In light of these results and given that HDAg interacted with MOV10, we next tested if enhanced MOV10 levels could reduce HDV-dependent ISG induction (Fig. 4F, Supplementary Fig. 4C,D). Strikingly, overexpression of MOV10 in HepG2/HDV cells did not affect LINE-1 RNA levels, but significantly reduced IFN-β, IFIT1 and CXCL10 mRNA levels. Together, these data establish endogenous LINE-1 RNA as a major driver of interferon-stimulated gene expression during HDV replication and functionally link HDAg-MOV10 interaction to MDA5-dependent innate immune activation.

**Figure 4.**
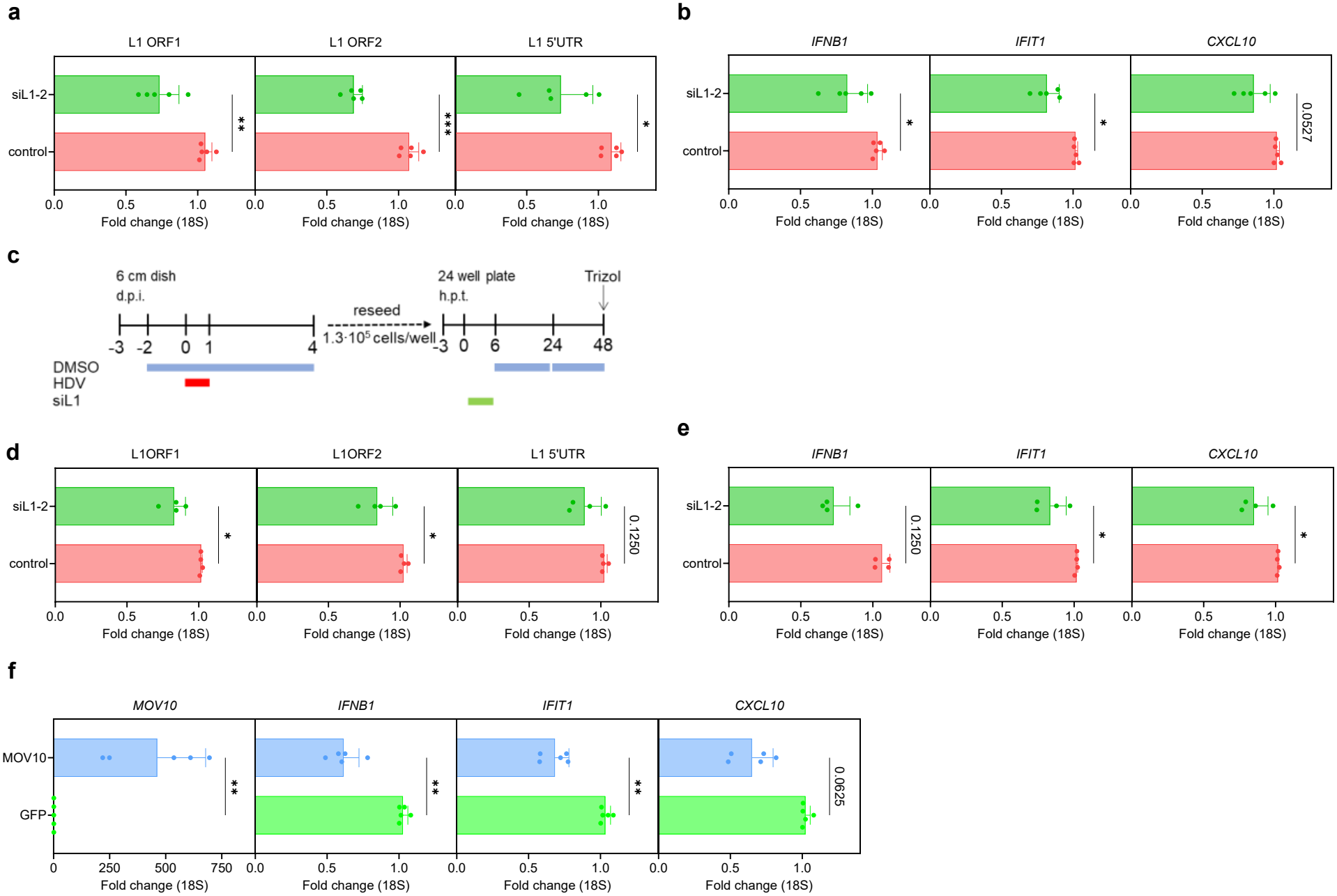
Endogenous LINE-1 RNA drives interferon responses during HDV replication. (a-b) HepG2/HDV cells were treated with LINE-1-targeting siRNA or control siRNA. 48 h.p.t., total RNA was isolated and LINE-1 (a) and ISG (b) expression levels were determined by qRT-PCR (n= 5, 2-3 technical replicates each). (c-e) HepG2/NTCP MDA5 cells were infected with HDV, split at 4 d.p.i. and transfected with LINE-1-targeting siRNA as schematically depicted in (c). 48 h.p.t., cells were analysed as in (a-b) for LINE-1 (d) and ISG (e) expression (n= 4, technical quadruplicates each). (f) HepG2/HDV cells were transfected with MOV10 or GFP and assessed for ISG levels 48 h.p.t. (n=5, technical triplicates each). All data is shown as mean ±SD. Statistical analysis was performed using paired t-test (a-b,d-e) or Wilcoxon-test (d-e, f). *p ≤ 0.05 **p ≤ 0.01 ***p ≤ 0.001.

### Impaired MOV10-mediated LINE-1 sequestration enables MDA5 activation during HDV infection

To define the mechanistic basis by which the HDAg-MOV10 interaction promotes MDA5 activation, we examined whether HDV infection compromises MOV10-mediated sequestration of LINE-1 RNA. We first checked whether HDV infection and replication directly affected MOV10 mRNA or protein levels, but did not observe any significant differences (Supplementary Fig. 5A-C). To screen for a possible globally reduced binding of MOV10 to dsRNA, we performed dsRNA-targeting immunoprecipitation experiments on HDV- or mock infected HepG2/NTCP-MDA5 cells (Fig. 5A, B). By assessing RNA-protein interaction by Western Blot and band intensity quantification, we observed a strongly reduced binding of MOV10 to dsRNA in HDV-infected cells. To confirm the observed effect for decreased LINE-1 binding, we performed immunoprecipitation of HDV- or mock infected HepG2/NTCP-MDA5 cells targeting endogenous MOV10 (Fig. 5C, Supplementary Fig. 5D). Quantifying the individual LINE-1 regions in qRT-PCR, we indeed observed a marked reduction in binding of LINE-1 RNA to MOV10 in HDV-infected cells. In contrast, we did not observe an obvious binding of HDV RNA, contradicting a potential competitive inhibition of LINE-1 RNA binding (Supplementary Fig. 5E). To directly link reduced LINE-1 binding by MOV10 to the ISG response during HDV infection, we performed MOV10 immunoprecipitations over a period of six days of infection while monitoring the IFIT1 expression levels (Fig. 5D). Of note, LINE-1 binding by MOV10 negatively correlated with IFIT1 induction (all r ≤ -0.5193, p ≤ 0.0272), while no such correlation was observed for GAPDH mRNA used as a control (p = 0.5442). Collectively, these data define impaired MOV10-mediated LINE-1 sequestration as a key mechanism underlying MDA5 activation during HDV infection.

**Figure 5.**
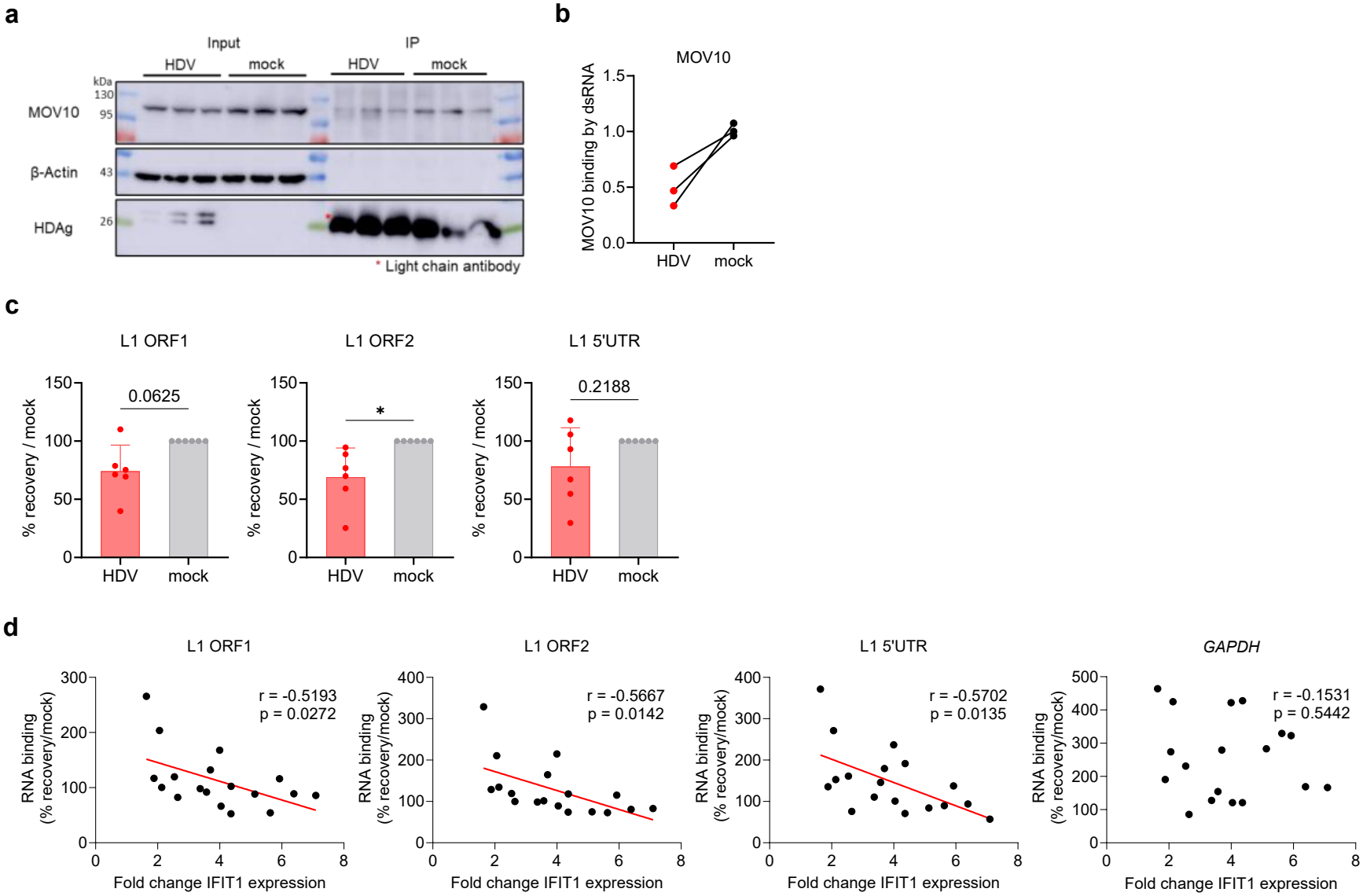
Impaired LINE-1 sequestration by MOV10 enables MDA5 activation during HDV infection. (a) HepG2/NTCP MDA5 cells were HDV- or mock infected and subjected to dsRNA immunoprecipitation 5 d.p.i. Western Blot analysis of one representative cropped Blot shown for indicated proteins. (b) Band intensities of (a) were analyzed and mean band intensity was calculated in relation to Input samples prior to normalization to mock samples(n=3, technical triplicates). (c) HDV- or mock infected HepG2/NTCP MDA5 cells were subjected to endogenous MOV10 immunoprecipitation. qRT-PCR were carried out for the indicated RNAs. RNA binding was calculated first in relation to Input, followed by normalisation to mock samples. Data is depicted as mean ±SD (n=6, with technical duplicates-triplicates). (d) HDV-infected HepG2/NTCP MDA5 cells were harvested for six days p.i, cells of each day were subjected to MOV10 IP as in (c) and IFIT1 mRNA expression was monitored by qRT-PCR. RNA binding was plotted against IFIT1 mRNA expression, both normalized to uninfected cells. Data is depicted as mean ±SD (n=3 with 6 days and technical duplicates each). Statistical analysis was performed with Wilcoxon test (c) and Pearson correlation coefficients were calculated for (d).

### Direct interaction between HDAg and MOV10 causes the impairment of LINE-1 RNA sequestration

To define the molecular mechanism by which HDV interferes with MOV10-mediated control of LINE-1 RNA, we functionally characterized the interaction of HDAg with MOV10. By performing endogenous MOV10 IPs in Huh7 cells transiently overexpressing either of the two HDAg isoforms, we observed a marked reduction in MOV10-bound LINE-1 RNA compared to controls (Fig. 6A, Supplementary Fig. 6A). We concluded that HDAg itself is sufficient to impair the LINE-1 binding capacity by MOV10. However, as explored before (Supplementary Fig. 3B), overexpressed HDAg sequesters LINE-1 RNA itself, likely abolishing a possible immune activation in this setting.

**Figure 6.**
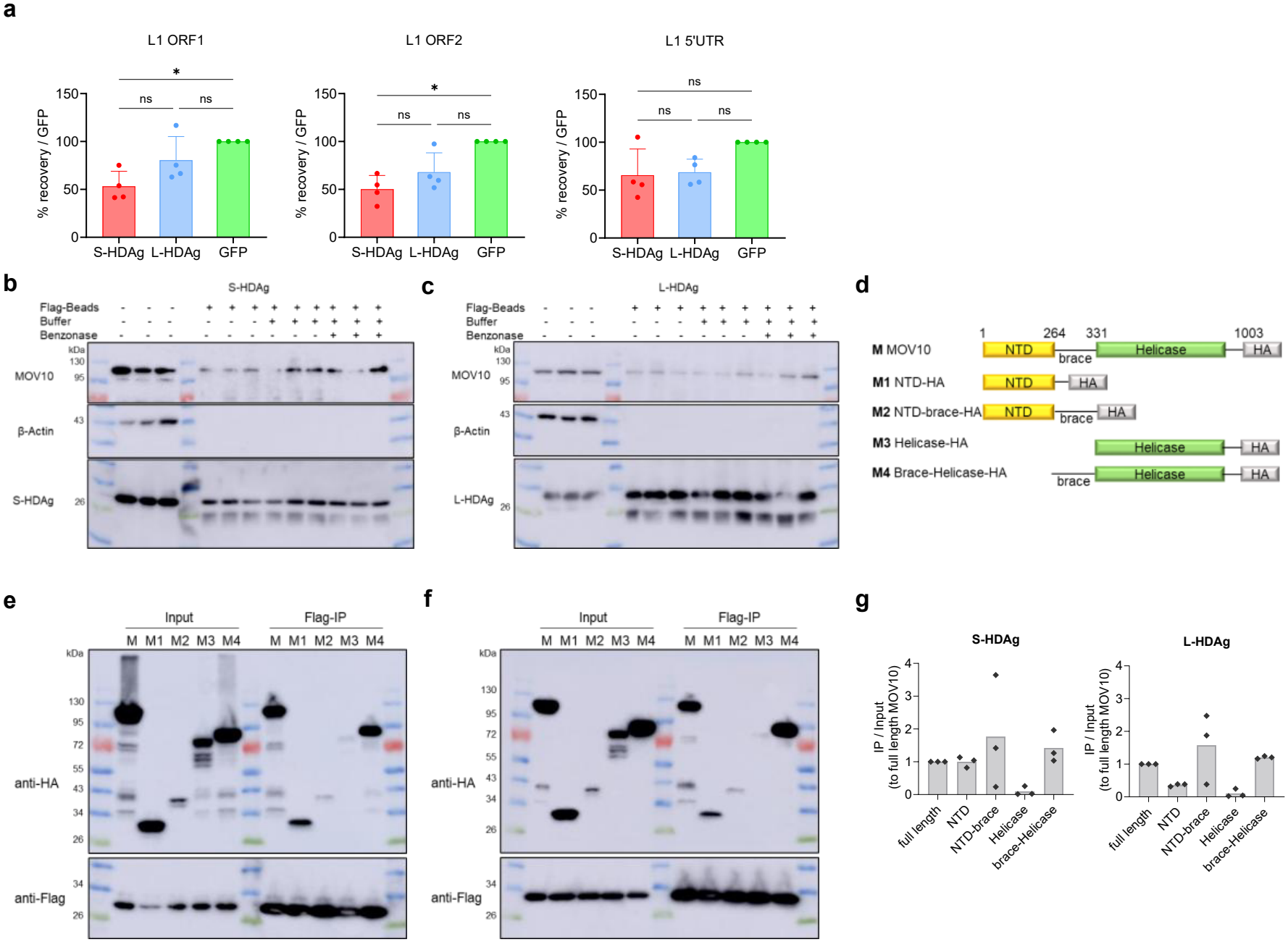
Direct interaction between HDAg and MOV10 impairs LINE-1 RNA binding. (a) Huh7 cells were transfected with S- or L- isoforms of HDAg or empty vector controls and Immunoprecipitation targeting endogenous MOV10 was carried out. qRT-PCR was carried out for the indicated RNAs. Data is depicted as mean ±SD (n=3, technical duplicates) and statistical analysis was done using Two-way ANOVA followed by Šídák’s multiple comparisons test. *p ≤ 0.05 (b-c) HepG2/NTCP cells were transfected with S-HDAg (b) or L-HDAg (c) and subjected to Flag pulldown. Beads were left untreated, incubated in Benzonase buffer only or with Benzonase. Western Blot analysis of interacting proteins was carried out. One representative cropped Blot shown. (d) Schematic representation of MOV10 constructs used in (e-g). NTD denotes the N-terminal domain while HA indicates a hemagglutinin Tag. Numbers indicate amino acid position. (e-f) Huh7 cells were co-transfected with S-HDAg (e) or L-HDAg (f) and the indicated HA-tagged MOV10 domains. Flag-pulldown targeting HDAg was carried out and Western Blot analysis was performed to identify interacting MOV10 domains. One representative cropped Blot of three independent experiments shown. (g) Band intensities of (e-f) were quantified for three independent experiments. IP band intensities were set in relation to Input band intensities, prior to normalization to full length MOV10 as reference.

To address the question whether HDAg binds to MOV10 directly or indirectly via an RNA-mediated interaction, we performed Flag-HDAg IPs in which potentially linking nucleic acids were removed by Benzonase treatment. Efficacy of Benzonase treatment was confirmed by representative qPCR for GAPDH and L1ORF1 RNA (Supplementary Fig. 6B). MOV10 remained associated with HDAg after nuclease treatment, indicating a direct, RNA-independent interaction between the two proteins (Fig. 6B,C). To further investigate which MOV10 domain binds to HDAg, we constructed hemagglutinin-(HA) tagged MOV10 mutants, separating helicase and N-terminal domain (NTD) regions (Fig. 6D) ^42^. We co-transfected Flag-HDAg and MOV10 constructs, performed Flag-HDAg pulldowns and detected the different MOV10 domains by Western Blot (Fig. 6E-G). All MOV10 constructs were detectable. While M1 (NTD only) and M2 (NTD-brace) were similarly bound by S-HDAg, L-HDAg binding of the NTD was strongly dependent on the presence of the brace region. Remarkably, M3 (Helicase only) was only bound weakly by both proteins while M4 (brace-Helicase) was strongly bound, to a similar extent as full length MOV10. Thus, we concluded that HDAg binds to MOV10 both at the NTD and at the interface between brace and helicase domain, with the brace region decisively influencing HDAg binding. Since the helicase region constitutes the RNA-binding domain of MOV10, we suggest that the observed protein-protein interaction impairs dsRNA binding during HDV infection. In summary, these results demonstrate that HDAg directly compromises the LINE-1-sequestering function of MOV10, thereby increasing accessibility of endogenous RNA to MDA5 and enabling innate immune activation.

## Discussion

While MDA5 has been described as a key sensor during HDV infection, the identity of the activating RNA and the mechanism enabling its recognition remained unclear ^11, 12, 24, 43^. Here, we show that LINE-1 RNA activates MDA5 upon HDV infection without detectable changes in LINE-1 abundance, as HDAg impairs the dsRNA-binding capacity of MOV10 and thereby reduces MOV10-dependent sequestration of LINE-1. Using MDA5 iCLIP and RNase protection assays that preserve compartmentalization and protein sequestration, we identified LINE-1-derived RNA as the major MDA5-associated RNA species during HDV infection. While MDA5 activation by unedited Alu elements has been reported ^19, 20, 21, 22, 23^, we did not observe increased amounts of unedited Alu elements during HDV infection. Though we do not exclude a minor contribution of Alu RNA, our findings identify LINE-1 as the principal endogenous MDA5 ligand in HDV infection. On the functional level, we further demonstrated LINE-1 to be the major immune activating RNA species in HDV replicating cells by miRNA- and siRNA-based knockdown. As neither MDA5 iCLIP, co-immunoprecipitation nor RNase protection assays revealed enrichment of HDV RNA indicative of MDA5 binding, we conclude that MDA5 activation in this setting is not driven by HDV RNA itself but by viral gene products that perturb host RNA sequestration.

Previous studies linked retroelement-mediated IFN induction to increased transcription and elevated LINE-1 RNA abundance in autoimmune disease, cancer, and Chagas disease ^25, 44, 45, 46, 47, 48, 49, 50^. Regarding retroelements other than LINE-1, recent transcriptome-wide analyses of MDA5-bound RNAs during EMCV and SARS-CoV-2 infection revealed extensive MDA5 association with endogenous repetitive sequences, and mainly with abundant Alu-derived RNAs ^16^. Here we show that viral interference with MOV10 can convert LINE-1 RNA into an immune-activating ligand.

In this setting, endogenous RNA recognition occurs without increased RNA abundance or ADAR1 impairment. This difference likely reflects the distinct disease context. Whereas previous analyses examined acute infections with positive-strand RNA viruses that replicate via viral RNA-dependent polymerases, HDV establishes a chronic infection and relies on host RNA polymerase II, indicating a different regulatory environment for endogenous RNA sensing.

To identify the host mechanism controlling LINE-1 recognition, we investigated which cellular factors are targeted by HDV and found that HDAg directly interacts with the LINE-1-binding protein MOV10. This interaction was also reported by Haussecker et al. who identified MOV10 as an HDV-interacting host factor and suggested a pivotal role of MOV10 in HDV replication ^8^. We further investigated whether the interaction between HDAg and MOV10 triggers the LINE-1-dependent ISG response. As neither MOV10 nor LINE-1 levels changed during infection, we examined whether HDV affects the RNA-binding capacity of MOV10. We indeed found HDV infection and HDAg expression to result in a decreased ability of MOV10 to bind dsRNA in general, and LINE-1 in particular. Strikingly, the HDV-induced reduction in LINE-1 binding by MOV10 correlated with the increase in ISG levels. Previous studies in cancer models reported that increased LINE-1 expression can drive interferon responses and that these effects are enhanced by loss of MOV10 ^47, 51^. In the case of HDV infection, our data demonstrate that immune activation however occurs without increased LINE-1 levels and instead results from viral protein-mediated impairment of MOV10-dependent sequestration.

Remarkably, overexpression of HDAg alone was sufficient to decrease the RNA-binding capacity of MOV10. While HDAg overexpression does not result in ISG induction ^11^, we speculate this to be due to the substantial higher HDAg levels in the overexpression setting. In line with our HDAg protection assays, this leads HDAg to directly bind and sequester LINE-1 RNA, presumably abolishing interferon induction. In further mechanistic studies, we found HDAg to interact with MOV10 via a direct protein-protein interaction at both the helicase and the NTD domain. The HDAg-MOV10 association was independent of LINE-1 RNA linkage and therefore stable upon RNase digestion. Further, we did not observe an interaction between MOV10 and viral RNA, so we do not assume a competitive inhibition between LINE-1 and viral RNA in MOV10 binding. We thus conclude that the direct interaction between HDAg and MOV10 decreases the sequestration of LINE-1 by MOV10, thereby enabling MDA5 activation and interferon induction.

Consistent with the concepts of “altered self” and effector-triggered immunity, our results provide evidence on how innate immune activation during viral infection can arise from viral disruption of host RNA homeostasis, leading to exposure of endogenous RNA ligands, rather than direct sensing of viral RNA ^13, 16, 17, 18, 52, 53, 54^. As dysregulated LINE-1 activity has been linked to genome instability and tumorigenic processes, impaired LINE-1 binding by MOV10 may have consequences beyond innate immune activation ^55, 56, 57^. While the impact of these mechanisms on HDV-associated liver pathology requires further investigation, our findings suggest that viral disruption of LINE-1 homeostasis may contribute to interferon-driven immunopathogenesis.

## Acknowledgements

This work was supported by the Deutsche Forschungsgemeinschaft (DFG, German Research Foundation) – 506550754 (SJ), by the BMBF-funded "Bonn & Melbourne Academy for Excellence in ImmunoSciences/Infection (BM-AXIS)" program (FKZ: 01DR17023), under Germany’s Excellence Strategy – EXC2151 – 390873048 (to HK and SJ) and by mRNAVictoria grant OPP2841400 (to NGS). The authors thank Marco Binder, Ulrike Protzer and Stephan Urban for providing cell lines. We further thank Bianca Broske for excellent technical assistance, Saya Satoh for fruitful discussions and Laura Elizabeth Pearson for critically proofreading of the manuscript. We thank the HPC Cluster of the University of Bonn for computational resources and the Core Facility for Analytical Proteomics of the University of Bonn for mass spectrometry measurements.

## Data availability statement

The iCLIP sequencing data are deposited in a public repository (Bonndata, https://doi.org/10.60507/FK2/OLZUSM) and made available upon acceptance of the manuscript.

## Disclosure statement and competing interests

The authors state they have no competing interests or disclosures.

Supplementary information accompanies the manuscript on the Experimental & Molecular Medicine website (http://www.nature.com/emm/).

---

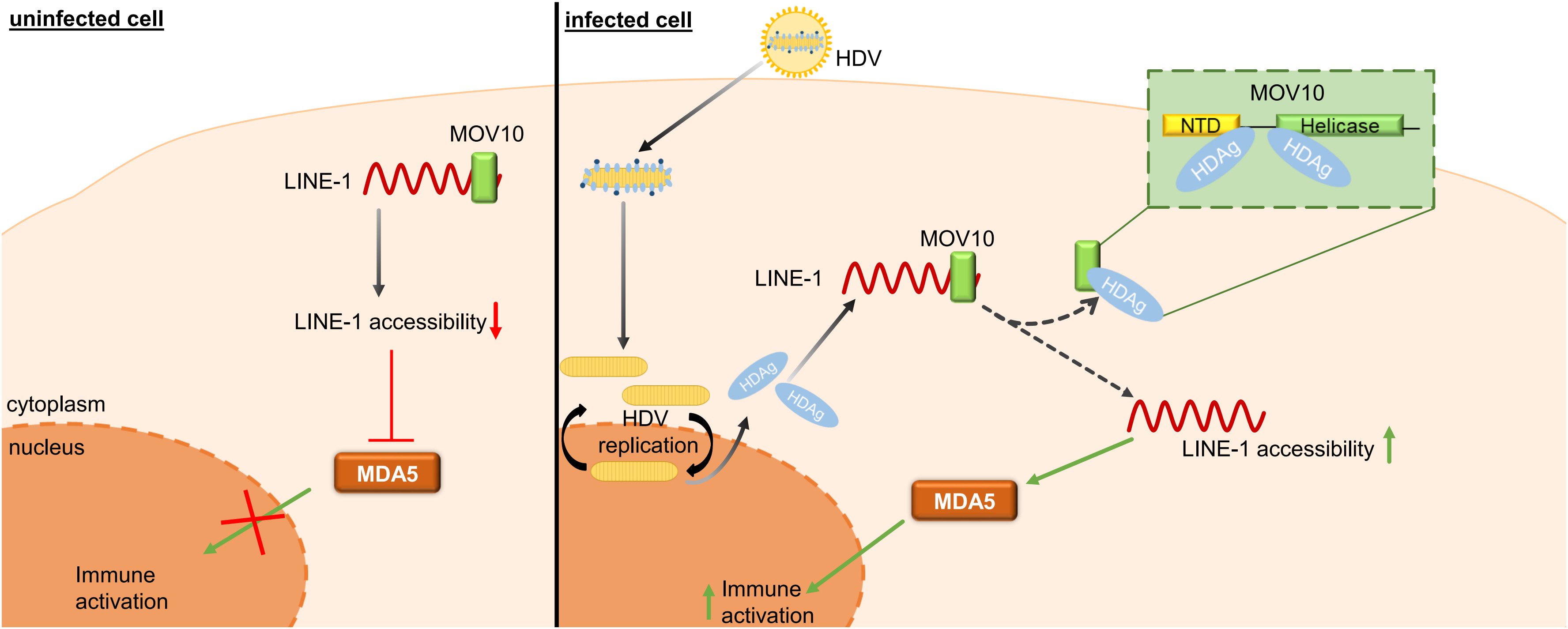

