## Supplementary for "Viral disruption of MOV10-LINE-1 complexes leads to MDA5 activation during hepatitis D virus infection"

*Supplementary Figures*

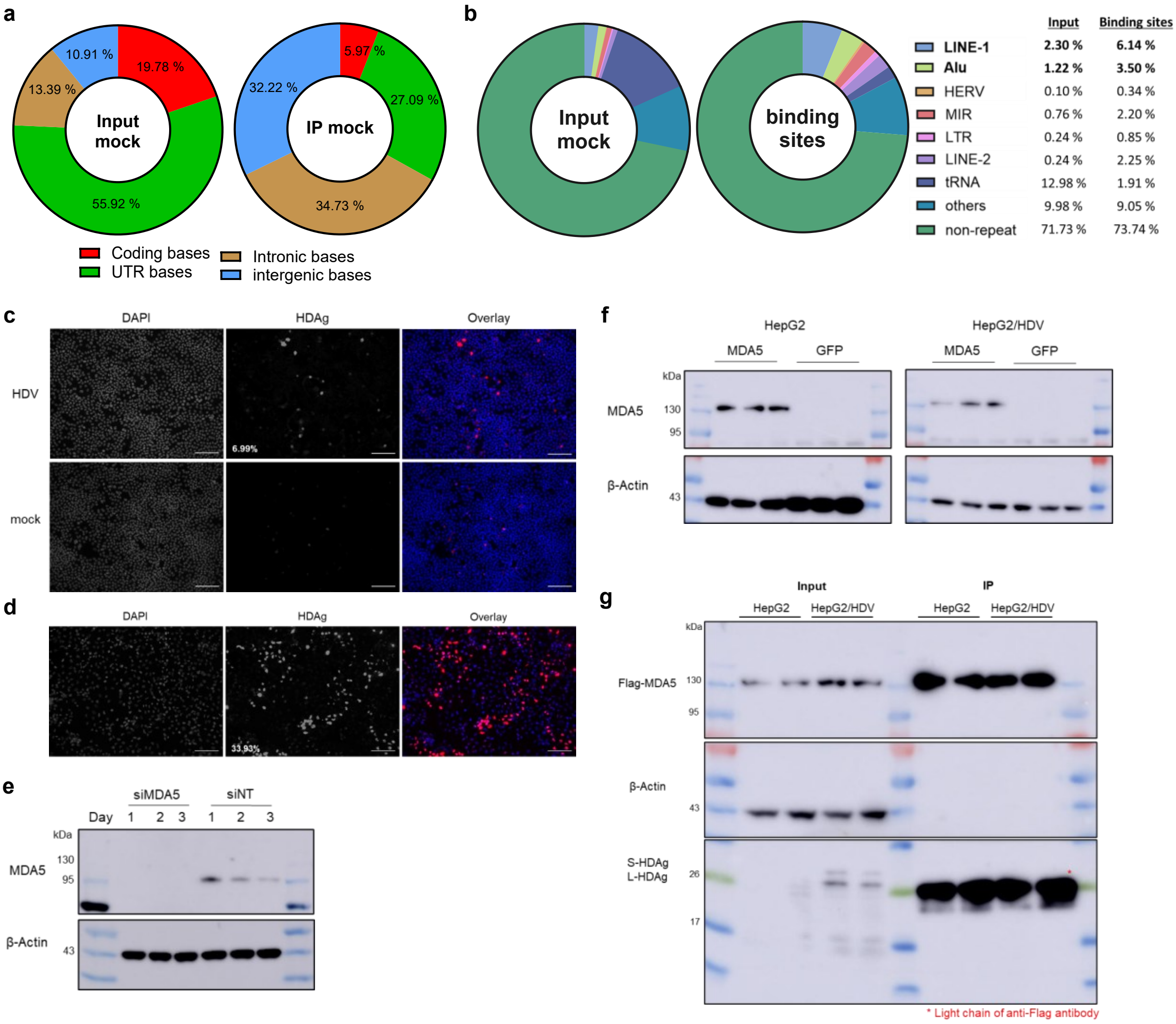


| | Input | Binding sites |
| --- | --- | --- |
| **LINE-1** | **2.30 %** | **6.14 %** |
| **Alu** | **1.22 %** | **3.50 %** |
| HERV | 0.10 % | 0.34 % |
| MIR | 0.76 % | 2.20 % |
| LTR | 0.24 % | 0.85 % |
| LINE-2 | 0.24 % | 2.25 % |
| tRNA | 12.98 % | 1.91 % |
| others | 9.98 % | 9.05 % |
| non-repeat | 71.73 % | 73.74 % |



**Supplementary Fig. 1. LINE-1 and Alu RNA are similarly bound by MDA5 in mock infected cells due to low infection rate.**

(a-b) Mock infected HepG2/NTCP cells were subjected to MDA5 iCLIP and examined for base content (a) or repetitive sequences (b). Repeats within binding sites in (b) were calculated in relation to the identified crosslinks. Percentages depict mean relative to total mapped reads of three infections.

(c-d) Immunofluorescence staining of HepG2/NTCP 5 d.p.i. with HDV (c) or HepG2/HDV (d). Scale bars represent 100 µm and percentage depicts mean HDAg positive cell number of ten pictures.

(e) MDA5 knockdown in HepG2/HDV cells was confirmed by Western Blotting on indicated days.

(f-g) Flag-MDA5 overexpression (f) and pulldown (g) was confirmed by Western Blotting. One representative experiment shown as cropped Blot.

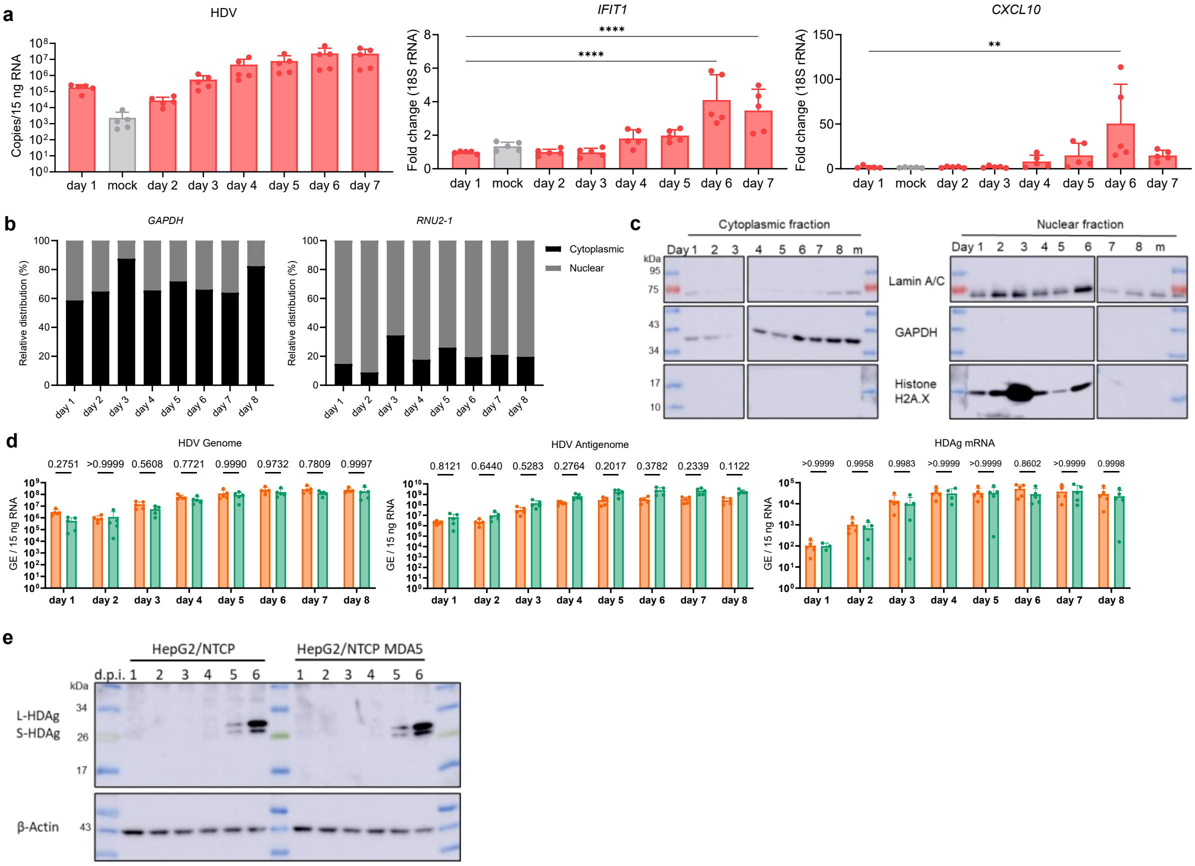


**Supplementary Fig. 2. Enrichment of cytoplasmic HDV RNA correlates with ISG induction in MDA5 overexpressing HepG2/NTCP.**

(a) HepG2/NTCP MDA5 were infected with HDV and harvested on indicated days. Total RNA was subjected to qRT-PCR targeting indicated genes. Values depict mean ±SD (n=5, technical triplicates each). Data was assessed for normality and comparison to day one was performed by Kruskal-Wallis Test. **$p \leq 0.01$ ****$p \leq 0.0001$.

(b-c) HepG2/NTCP MDA5 were infected as in (a). Cells were fractionated to cytoplasmic and nuclear fraction. Efficacy of fractionation was assessed by qRT-PCR (b), targeting *GAPDH* as cytoplasmic marker and *RNU2-1* as nuclear marker, and Western blotting (c). (b-c) depict one representative experiment. Blots were cropped for clarity.

(d) Cytoplasmic (orange circles) and nuclear (green circles) fractions of (b-c) were used for targeted qRT-PCR of the indicated HDV species. Values depict mean ±SD (n=5, technical duplicates-triplicates each). Statistical analysis was performed with One-Way ANOVA followed by Šídák's multiple comparisons test or mixed effects analysis.

(e) Infected cells were assessed for HDAg expression using Western Blot. One representative cropped image shown.

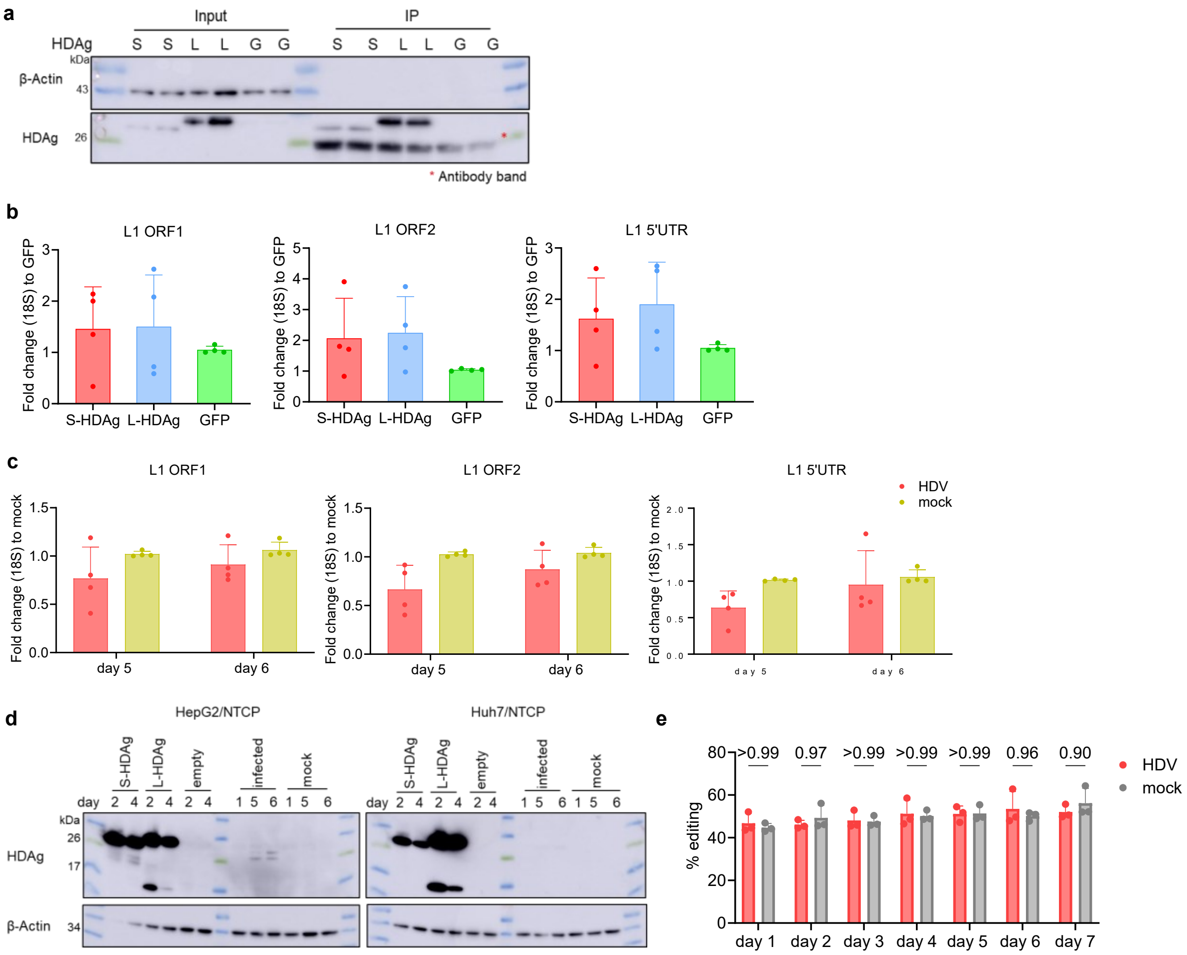



**Supplementary Fig. 3. HDAg overexpression shields LINE-1 from RNase A degradation.**

(a) HepG2/HDV cells were transfected with Flag-HDAg or Flag-GFP constructs and subjected to pulldown using Flag-Beads. Pulldown efficacy was verified by Western Blot of the indicated proteins. S and L indicate the respective HDAg isoforms while G denotes GFP. For clarity, only cropped Blots are shown.

(b) Huh7.5 empty vector/NTCP cells were transfected with HDAg or GFP encoding plasmids and subjected to the RNase A Protection Assay on day two p.t. LINE-1 enrichment was determined by qPCR (n=4).

(c) Huh7.5 empty vector/NTCP cells were infected with HDV and subjected to the RNase A Protection Assay on day five and six p.i. and LINE-1 RNA was detected in qPCR (n=4).

(d) HepG2/NTCP or Huh7/NTCP cells were either transfected with HDAg encoding plasmids or infected with HDV and harvested on indicated days. For comparison of HDAg expression levels, equal protein amounts were used for Western Blot. One cropped blot shown.

(e) HepG2/NTCP MDA5 cells were HDV or mock infected and total RNA was isolated on each day. SRP9 editing (chr1:225786911) was assessed using SRP9 targeting PCR followed by Sanger sequencing. Editing frequency was calculated by comparison of A and G peak heights with the formula $(A/(A+G))·100$ and mean±SD was plotted.

Data is depicted as mean ±SD (n=3, in technical triplicates) and statistical analysis was performed with One-Way ANOVA followed by Šídák's multiple comparisons test.

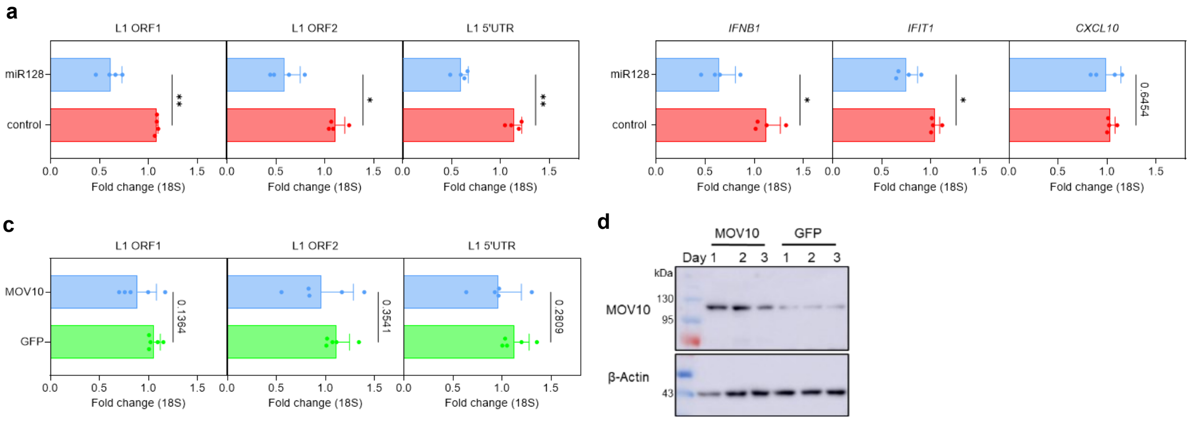


**Supplementary Fig. 4. miR128 mediated knockdown of LINE-1 RNA reduces ISG expres-sion**

(a-b) HepG2/HDV cells were transfected with a miR128 expressing plasmid or an empty control. 48 h.p.t., total RNA was isolated and LINE-1 (a) and ISG (b) expression levels were determined by qRT-PCR (n= 4, triplicates each).

(c) HepG2/HDV cells were transfected with MOV10 or GFP and assessed for LINE-1 levels 48 h.p.t. (n=5, technical triplicates each).

(d) MOV10 overexpression in HepG2/HDV cells was validated in Western Blot.

Data is shown as mean ±SD. Statistical analysis was performed using paired t-test.*p $\leq 0.05$ **p $\leq 0.01$.

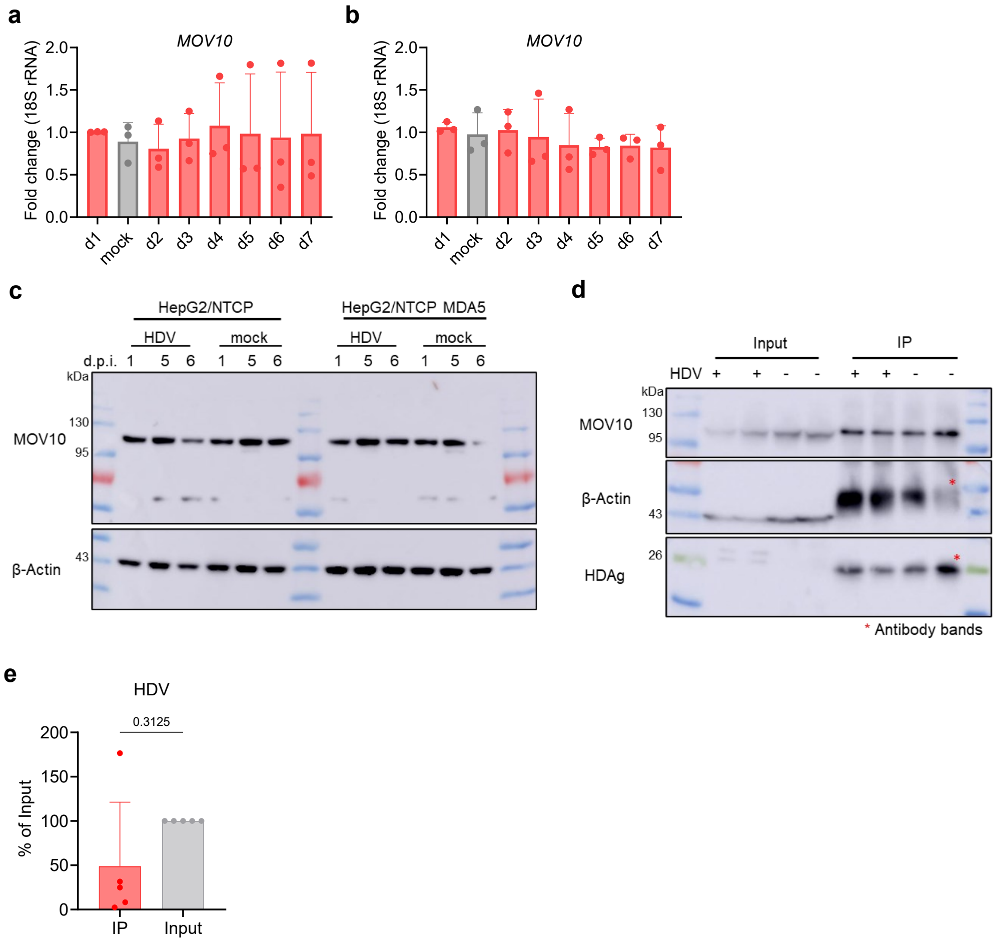


**Supplementary Fig. 5. MOV10 expression is stable in HDV infection and immuno-precipitation of endogenous MOV10 was confirmed with Western Blotting.**

(a-b) HepG2/NTCP (a) or HepG2/NTCP MDA5 (b) cells were infected with HDV and total RNA was isolated on indicated days. MOV10 mRNA levels were determined by qRT-PCR (n=3 in technical triplicates).

(c) MOV10 expression levels on indicated days were determined for HDV or mock infected HepG2/NTCP and HepG2/NTCP MDA5 by Western Blotting.

(d) HepG2/NTCP MDA5 cells were HDV or mock infected and harvested 5 d.p.i. Cell lysates were subjected to endogenous MOV10 immunoprecipitation which was validated by Western Blotting. One representative experiment shown.

(e) RNA isolated from (d) was subjected to qRT-PCR targeting HDV. Percentage of Input was calculated as relative amount IP normalized to relative amount in Input. Data is depicted as mean ±SD (n=5, with duplicates-triplicates) and statistical analysis was performed with Wilcoxon-Test.

All Blots were cropped for clarity.

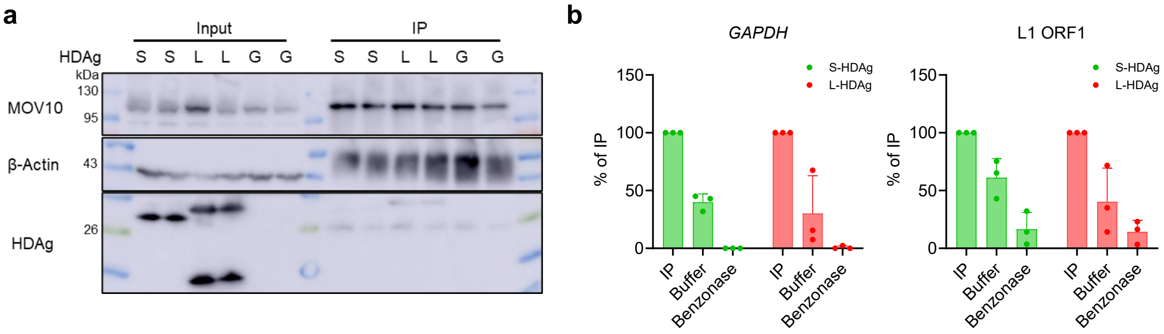


**Supplementary Fig. 6. HDAg directly interacts with MOV10.**

(a) Huh7 cells were transfected with HDAg or an empty vector control and Immunoprecipitation targeting endogenous MOV10 was carried. Western Blot analysis was performed on indicated proteins. S and L indicate the respective HDAg isoforms while G denotes GFP. One representative cropped blot shown.

(b) qPCR analysis confirming the Benzonase treatment of Fig. 6 (b-c). Representative results for GAPDH and L1ORF1 RNA degradation are shown.

*Supplementary Table S1: List of antibodies, plasmids and reagents used in this study*

| Name | Reference or Source | Cat no. |
| --- | --- | --- |
| **Recombinant DNA** | | |
| PiggyBac cDNA Expression Vector | Systems Biosciences, Palo Alto, CA, USA | #PB513B-1 |
| Super PiggyBac Transposase Expression Vector | Systems Biosciences, Palo Alto, CA, USA | #PB210PA-1-SBI |
| pSVL(D3) | Kuo et al., 1989 | n/a |
| pEF-Strep-Flag-hMDA5 | kind gift of Prof. Fujita | n/a |
| pcDNA3.1/MOV10 | this work | n/a |
| pcDNA3.1/AcGFP-TwinStrep-Flag | this work | n/a |
| pEF/AcGFP-TwinStrep-Flag | kind gift of Prof. Fujita | n/a |
| pcDNA3.1(+) | Thermo Fisher, Waltham, MA, USA | #V79020 |
| pcDNA3.1/Flag-HDsAg | this work | n/a |
| pcDNA3.1/Flag-HDlAg | this work | n/a |
| pCMV-miR128 | OriGene, Rockville, MD, USA | #SC400110 |
| pCMV-miR control | this work | n/a |
| pcDNA3.1/MOV10 M | this work | n/a |
| pcDNA3.1/MOV10 M1 | this work | n/a |
| pcDNA3.1/MOV10 M2 | this work | n/a |
| pcDNA3.1/MOV10 M3 | this work | n/a |
| pcDNA3.1/MOV10 M4 | this work | n/a |
| **Antibodies** | | |
| rabbit anti-mouse IgG-HRP | Cell Signalling Technology, Danvers, MA, USA | #7076 |
| mouse anti-rabbit IgG-HRP | Cell Signalling Technology, Danvers, MA, USA | #7074 |
| β-Actin, HRP | Cell Signalling Technology, Danvers, MA, USA | #5125 (clone 13E5) |
| HDAg (pangenotypic) | Kerafast, Newark, CA, USA | #EHD001(clone FD3A7) |
| hMDA5 | Enzo, Farmingdale, NY, USA | #ALX210935C100 |
| hADAR1 | Thermo Fisher, Waltham, MA, USA | #PA5-21369 |
| hMOV10 | Biomol, Hamburg, GER | #B2764-A301-571A |
| L1ORF1p | Merck, Darmstad, GER | #MABC1152 (clones 4H1) |
| Lamin A/C | Santa Cruz Biotechnologies, Santa Cruz, TX, USA | #sc-376248 (clone E1) |
| Histone H2A.X | Santa Cruz Biotechnologies, Santa Cruz, TX, USA | #sc-517336 (clone 938CT5.1.1) |
| GAPDH, HRP | Cell Signalling Technology, Danvers, MA, USA | #3683S (clone 14C10) |

| | | |
|---|---|---|
| Anti-Flag M2, HRP | Merck, Darmstadt, GER | #A8592 |
| HA-Tag, HRP | Cell Signalling Technology, Danvers, MA, USA | # 2999S (clone 6E2) |
| goat anti Mouse IgG, Alexa Fluor594 | Thermo Fisher, Waltham, MA, USA | #A11032 |
| anti-ds RNA J2 | Jena Biosciences, Jena, GER | #RNT-SCI-10010200 |
| anti-MDA5 mAb16 | Sampaio et al, 2025 | n/a |
| anti-MDA5 mAb22 | Sampaio et al, 2025 | n/a |
| **Chemicals, Enzymes and other reagents** | | |
| High capacity cDNA Reverse Transcription Kit | Applied Biosystems, Waltham, MA, USA | #4368813 |
| Direct-zol RNA Microprep kit | Zymo, Irvine, CA, USA | #R2062 |
| Fast SYBR Green Master Mix | Applied Biosystems Waltham, MA, USA | #4385614 |
| TaqMan Fast Advanced Master Mix | Applied Biosystems Waltham, MA, USA | #4444558 |
| PowerUp SYBR Green Mastermix | Applied Biosystems Waltham, MA, USA | #A25777 |
| Superscript III Transcriptase | Thermo Fisher, Waltham, MA, USA | #18-080-044 |
| Q5® High-Fidelity 2X Master Mix | NEB, Ipswich, MA, USA | #M0492S |
| Wizard SV Gel and PCR Clean-Up System | Promega, Madison, WI, USA | #A9282 |
| Dynabeads Antibody Coupling Kit | Thermo Fisher, Waltham, MA, USA | #14311D |
| DMEM | Thermo Fisher, Waltham, MA, USA | #41965062 |
| Fetal bovine serum | Thermo Fisher, Waltham, MA, USA | #10438026 |
| Penicillin-Streptomycin | Thermo Fisher, Waltham, MA, USA | #15140122 |
| non-essential amino acids | Thermo Fisher, Waltham, MA, USA | #11140035 |
| Sodium pyruvate | Thermo Fisher, Waltham, MA, USA | #11360039 |
| Puromycin | Invivogen, San Diego, CA, USA | #ant-pr-1 |
| L-glutamine | Thermo Fisher, Waltham, MA, USA | #25030024 |
| G418 | Thermo Fisher, Waltham, MA, USA | #10131035 |
| Blasticidin | Invivogen, San Diego, CA, USA | #ant-bl-1 |
| Sodium chloride | AppliChem, Darmstadt, GER | #A2942 |

| | | |
| --- | --- | --- |
| DMSO | Sigma-Aldrich, St. Louis, MO, US | #D2650 |
| PEG6000 | AnalytiChem, Duisburg, GER | #11095345 |
| Trizol | Invitrogen, Carlsbad, CA, USA | #15596018 |
| DNase I | Roche, Basel, Switzerland | #4716728001 |
| PEI max | Polysciences, Warrington, PA, USA | # 24765-1 |
| Fugene HD | Promega, Madison, WI, USA | #E2311 |
| RNAiMax | Thermo Fisher, Waltham, MA, USA | #13778075 |
| RNase A | Merck, Darmstad, GER | #R6513 |
| 10 x RIPA buffer | Merck, Darmstad, GER | #20188 |
| HEPES | AppliChem, Darmstadt, GER | #A1069 |
| NaCl | AppliChem, Darmstadt, GER | #A2942 |
| $MgCl_2$ | AppliChem, Darmstadt, GER | #A4425 |
| DTT | Thermo Fisher, Waltham, MA, USA | #20290 |
| IGEPAL CA-630 (NP-40) | Merck, Darmstad, GER | #I8896 |
| RNase Inhibitor, murine | NEB, Ipswich, MA, USA | #M0314L |
| Halt™ Protease Inhibitor | Thermo Fisher, Waltham, MA, USA | #78437 |
| Protein G Dynabeads | Thermo Fisher, Waltham, MA, USA | #10-004-D |
| Proteinase K | Thermo Fisher, Waltham, MA, USA | #25530049 |
| MaXtract High Density Tubes | Qiagen, Hilden, GER | #129046 |
| Anti-FLAG® M2 Magnetic Beads | Merck, Darmstadt, GER | #M8823 |
| Anti-Flag Magnetic Beads | MedChemExpress, Monmouth Junction, NJ, USA | #HY-K0207 |
| Pierce™ Anti-DYKDDDDK Magnetic Agarose | Thermo Fisher, Waltham, MA, USA | #A36797 |
| Benzonase | Merck, Darmstadt, GER | #70746 |
| DOC | Sigma-Aldrich, St. Louis, MO, US | #D6750 |
| EDTA | Biomol, Hamburg, GER | #E2210 |
| SDS | Sigma-Aldrich, St. Louis, MO, US | #75746 |
| KCl | Merck, Darmstadt, GER | #1049360 |
| EGTA | AppliChem, Darmstadt, GER | #A0878 |
| PMSF | AppliChem, Darmstadt, GER | #A0999 |
| Tris/HCl (pH8.0) | AppliChem, Darmstadt, GER | #A4577 |

| | | |
|---|---|---|
| Tris/HCl (pH7.4) | AppliChem, Darmstadt, GER | #A3981 |
| Tris/HCl (pH6.8) | AppliChem, Darmstadt, GER | #A4987 |
| 20x TBS buffer | Thermo Fisher, Waltham, MA, USA | #28358 |
| RNase A | Affymetrix, Santa Clara, CA, USA | #70194Y |
| T4 RNA Ligase I | NEB, Ipswich, MA, USA | #M0437M |
| **Software** | | |
| GraphPad Prism V10 | GraphPad Software | |
| GelQuantNET V1.7.8 | biochemlabsolutions.com | |
| ApE V3.0.4 | M. Wayne Davis | |
| Unipro UGENE V50 | Okonechnikov K, Bioinformatics 2012 | |
| SnapGene Viewer V5.3 | www.snapgene.com | |
| BZ-X800 Viewer | Keyence | |
| BZ-X800 Analyzer | Keyence | |
| Fastx-trimmer | http://hannonlab.cshl.edu/fastx_toolkit | |
| Flexbar V3.5 | https://github.com/seqan/flexbar | |
| FastQC V0.11.9 | https://www.bioinformatics.babraham.ac.uk/projects/fastqc/ | |
| SAMtools V1.16.1 | https://github.com/samtools/ | |
| BEDTools V2.30.0 | https://github.com/arq5x/bedtools2 | |
| BAMTools V2.5.2 | https://github.com/pezmaster31/bamtools | |
| RepeatMasker | https://www.repeatmasker.org | |
| STAR V2.7.10 | https://github.com/alexdobin/STAR | |
| Picard V3.4.0 | https://broadinstitute.github.io/picard/ | |
| Subread V2.1.1 | https://github.com/ShiLab-Bioinformatics/subread | |
| PureCLIP V1.3.1 | https://github.com/skrakau/PureCLIP | |
| UCSC Genome Browser | http://genome.ucsc.edu | |

*Supplementary Table S2: List of cell lines used in this study*

| Name | Citation | Supplier | Cat no. | Passage no. | Authentication test method |
| --- | --- | --- | --- | --- | --- |
| HepG2 | | kind gift by Ulrike Protzer (TUM, GER) | n/a | 6-30 | Morphology, Mycoplasma test |
| HepG2/NTCP | | kind gift by Ulrike Protzer (TUM, GER) | n/a | 12-30 | Morphology, Mycoplasma test |
| HepG2/NTCP MDA5 | this work | | n/a | 12-30 | Morphology, Mycoplasma test, PCR/WB for MDA5 |
| Huh7 | | kind gift by Ulrike Protzer (TUM, GER) | n/a | 11-30 | Morphology, Mycoplasma test |
| Huh7-END | | kind gift of Stephan Urban (University of Heidelberg, GER) | n/a | 6-25 | Morphology, Mycoplasma test |
| Huh7/HDV | this work | | n/a | 8-30 | Morphology, Mycoplasma test, PCR/WB for HDAg |
| HepG2/HDV | this work | | n/a | 6-30 | Morphology, Mycoplasma test, PCR/WB for HDAg |
| Huh7.5 MDA5 | | kind gift of Marco Binder (University of Heidelberg, GER) | n/a | 5-10 | Morphology, Mycoplasma test |
| Huh7.5 MDA5/NTCP | this work | | n/a | 10-30 | Morphology, Mycoplasma |

| | | | | | |
|---|---|---|---|---|---|
| | | | | | test, PCR for NTCP |
| Huh7.5 empty vector | | kind gift of Marco Binder (University of Heidelberg, GER) | n/a | 5-10 | Morphology, Mycoplasma test |
| Huh7.5 empty vector/NTCP | this work | | n/a | 10-30 | Morphology, Mycoplasma test, PCR for NTCP |

*Supplementary Table S3: List of oligonucleotides used in this study*

| **Name** | **Sequence** | **Supplier** |
| --- | --- | --- |
| BamHI-HDV for | GGTATC GGA TCC TTG CGT CTC GCG TCC TTC | Thermo Fisher |
| NotI-HDV rev | GAT CGC GGC CGC TGC TGG GAA CAC CGG GGA | Thermo Fisher |
| BamHI-MDA5 for | ACTAGGATCCTGAGGAATTCTCTAGCCACC | Thermo Fisher |
| NotI-MDA5 rev | ATCGCGGCCGCCCTAATCCTCATCACTAA | Thermo Fisher |
| BamHI-NTCP for | ATC GGA TCCATGGAGGCCCACAACGCG | Thermo Fisher |
| NotI-NTCP rev | GAT CGC GGC CGCCTAGGCTGTGCAAGGGGAGC | Thermo Fisher |
| GAPDH for | ACTGCCAACGTGTCAGTGGT | Thermo Fisher |
| GAPDH rev | TTACTCCTTGGAGGCCATGT | Thermo Fisher |
| Tag HDV-GS RT | GATGACTGACTGCTGGTAGGCTACAGCCCCTCTCGGGAGCTGATCCTCCC | Thermo Fisher |
| Tag HDV-GS for | GATGACTGACTGCTGGTAGGCTACAGCCCCTCTCGGGAGCTGATCCTCCC | Thermo Fisher |
| HDV-GS rev | TCCTCGACTCGGACCGGCTC | Thermo Fisher |
| Tag HDV-AGS RT | CTGCACTAGGCTTCAGTCGTAGCCTACACTTCTTTCTTCCGGCCACCCAC | Thermo Fisher |
| Tag HDV-AGS for | CTGCACTAGGCTTCAGTCGTAGCCTAC | Thermo Fisher |
| HDV-AGS rev | TCCTCGCTCGGAACTTGGCT | Thermo Fisher |
| dT(20) | TTTTTTTTTTTTTTTTTTTT | Thermo Fisher |
| Tag HDAg mRNA for | GCCGCCCTGCAGTTTTTTTTTTTTT TTTTTTTGAGTGGAA | Thermo Fisher |
| HDAg mRNA rev | GACGAAAATCCCTGGCTGGG | Thermo Fisher |
| LINE1 5’UTR for | TAAACAAAGCGGCCGGGAA | Thermo Fisher |
| LINE1 5'UTR rev | AGAGGTGGAGCCTACAGAGG | Thermo Fisher |
| LINE1 ORF1 for | ACCTGAAAGTGACGGGGAGA | Thermo Fisher |
| LINE1 ORF1 rev | CCTGCCTTGCTAGATTGGGG | Thermo Fisher |
| LINE1 ORF2 for | CAAACACCGCATATTCTCACTCA | Thermo Fisher |

| | | |
| --- | --- | --- |
| LINE1 ORF2 rev | CTTCCTGTGTCCATGTGATCTCA | Thermo Fisher |
| Alu HK for | GAGGCTGAGGCAGGAGAATCG | Thermo Fisher |
| Alu HK rev | GTCGCCCAGGCTGGAGTG | Thermo Fisher |
| MOV10 forward | TCCGTCTCCTGTCCAAAGAAGG | adapted from Origene |
| MOV10 reverse | TTCTTGCTGGGAGCACTCACAC | adapted from Origene |
| ADAR1 forward | GGCAAGACTGTCACGTTAGTGG | adapted from Origene |
| ADAR1 reverse | GGAGCCTTTGACAGAGTAGGTC | adapted from Origene |
| SRP9 editing forward | CAGTACCAGACCTGGGAGGA | Thermo Fisher |
| SRP9 editing reverse | ATTCAGGAGGCTGAAGCAAG | Thermo Fisher |
| HindIII MOV10 for | TATA<br>AAGCTTATGCCCAGTAAGTTCAGCTGC | Thermo Fisher |
| BamHI MOV10 rev | TATA GGATCCAGAGCTCATTCCTCCACTC | Thermo Fisher |
| HindIII AcGFP for | TATA AAGCTT<br>ATGGTGAGCAAGGGCGCCGA | Thermo Fisher |
| BamHI AcGFP rev | GCGC GGATCC<br>TCATTTATCATCATCATCCT | Thermo Fisher |
| MOV10 construct M/M1/M2 for | TATA AAGCTTatgcccagtaagttcagctgc | Thermo Fisher |
| MOV10 construct M rev | TATA GGATCC TCA<br>AGCGTAATCTGGAACATCGTATGGGTATG<br>ATCCTCCTCCTCC<br>GAGCTCATTCCTCCACTCTGG | Thermo Fisher |
| MOV10 construct M1 rev | TATA GGATCC TCA<br>AGCGTAATCTGGAACATCGTATGGGTATG<br>ATCCTCCTCCTCC<br>GTTTCCGGTGATCCGGGTC | Thermo Fisher |
| MOV10 construct M2 rev | TATA GGATCC TCA<br>AGCGTAATCTGGAACATCGTATGGGTATG<br>ATCCTCCTCCTCC<br>CAGGGCTGTCTCCAGCTG | Thermo Fisher |
| MOV10 construct M3 for | TATA AAGCTT ATG<br>AAGTGGAGGAACTATGAGGTGA | Thermo Fisher |
| MOV10 construct M3/M4 rev | TATA GGATCC TCA<br>AGCGTAATCTGGAACATCGTATGGGTATG<br>ATCCTCCTCCTCC<br>GAGCTCATTCCTCCACTCTGG | Thermo Fisher |
| MOV10 construct M4 for | TATA AAGCTT ATG<br>CCTGTGGTGACCAATCGG | Thermo Fisher |

| | | |
|---|---|---|
| HDV (878) for | GGTGGAGATGCCATGCCG | Thermo Fisher |
| 5’flag-HDs/lAg | GGGGTACC ATG GAC TAC AAA GAC GAT GAC GAC AAG GGG GGG TCA GGG GGG TCAAGCCGGTCCGAGTC | Thermo Fisher |
| 3’HDsAg | TTT TCC TTT TGC GGC CGC CTA TGG AAA TCC CTG GTT TCC C | Thermo Fisher |
| 3'HDlAg | TTT TCC TTT TGC GGC CGC TCA CTG GGG TCG ACA AC | Thermo Fisher |
| HDV (947) rev | GCGGGTTTCCACTCACAG | Thermo Fisher |
| HDV (821) for | TTAGCCATCCGAGTGGACG | Thermo Fisher |
| HDV (1009) rev | GGATATACTCTTCCCAGCCG | Thermo Fisher |
| HDV (1576) for | TCCTCGACTCGGACCGGCTC | Thermo Fisher |
| HDV (24) rev | TCCTCGCTCGGAACTTGGCT | Thermo Fisher |
| HDV (819) for | CCCTTAGCCATCCGAGTGG | Thermo Fisher |
| HDV (908) rev | TCCTCTTCGGGTCGGCA | Thermo Fisher |
| hIFNB1 | Hs01077958_s1 | Thermo Fisher |
| hISG56 | Hs03027069_s1 | Thermo Fisher |
| hCXCL10 | Hs00171042_m1 | Thermo Fisher |
| 18S rRNA | Hs99999901_s1 | Thermo Fisher |
| hIFIH1 | Hs00223420_m1 | Thermo Fisher |
| RNU2-I | Hs02786874_gH | Thermo Fisher |
| hMDA5 siRNA | #sc-61010 | SCBT |
| control siRNA | #sc-37007 | SCBT |
| hIFNB1 | Hs01077958_s1 | Thermo Fisher |
| hISG56 | Hs03027069_s1 | Thermo Fisher |
| hCXCL10 | Hs00171042_m1 | Thermo Fisher |
| 18S rRNA | Hs99999901_s1 | Thermo Fisher |

*Supplementary methods*

### Cloning of plasmids and establishment of stable cell lines

The PiggyBac-HDV vector was cloned using the PiggyBac system by SBI (#PB513B-1, SBI, Palo Alto, CA, USA). The 1.2x HDV sequence was amplified from pSVL(D3) [24] using the primers BamHI-HDV for and NotI-HDV rev and ligated to the PiggyBac cDNA Expression Vector. The PiggyBac-wtMDA5 vector was generated accordingly using the primers BamHI-MDA5 for and NotI-MDA5 rev on the plasmid pEF-Strep-Flag-hMDA5. The PiggyBac-NTCP vector was generated likewise using primers BamHI-NTCP and NotI-NTCP on random cDNA of HepG2/NTCP.

Stable cell lines were established by co-transfecting cells with the respective vector and the Super PiggyBac Transposase Expression Vector (#PB210PA-1-SBI) according to the manufacturer’s instructions. 72 hours post transfection (h.p.t.), cells were selected with 5 µg/ml Puromycin to obtain polyclonal stable cells.

pcDNA3.1/MOV10 was created by amplifying human MOV10 cDNA from HepG2/NTCP derived random cDNA with the primers HindIII-MOV10 for and BamHI-MOV10 rev. The fragment was ligated to pcDNA3.1(+). pcDNA3.1/AcGFP-TwinStrep-Flag was constructed using HindIII-AcGFP for and BamHI-AcGFP rev primers on plasmid pEF/AcGFP-TwinStrep-Flag followed by ligation to pcDNA3.1(+). pCMV-miR control was created by cutting out the miR128 sequence from pCMV-miR128 using XhoI and SalI. pcDNA3.1/Flag-HDsAg and pcDNA3.1/Flag-HDlAg were created by amplification from pSVL(D3) using the primers 5’Flag-HDsAg/lAg paired with either 3’HDsAg or 3’HDlAg followed by ligation to pcDNA3.1 after KpnI and NotI digestion.

MOV10 domain constructs were created by amplification from the pcDNA3.1/MOV10 vector using primers that added the Flag-sequence as well as start and stop codons as needed. Fragments were ligated to pcDNA3.1(+). All used primers can be found in Supplementary Table S3.

### HDV Production and quantification

HDV Virus stock was produced as described [24]. Cells were seeded in DMEM supplemented with 10 % FCS, 100 Units/ml Penicillin and 100 µg/ml Streptomycin, 2 mM L-glutamine, 2.5 µg/ml Puromycin, 500 µg/ml G418 and 10 µg/ml Blasticidin. Three days post seeding, medium was exchanged to replication medium without selection antibiotics but supplemented with 0.5 % DMSO (#D2650, Sigma-Aldrich, St. Louis, MO, US). Supernatants were collected over a period of three weeks and were centrifuged 10 min at 2000 x g and 0.45 µm filtered. Virions were precipitated using 8 % (w/v) PEG6000 and 500 mM NaCl. Precipitated virions were resuspended in PBS. Stock concentrations were determined by RNA isolation, followed by cDNA synthesis using the High capacity cDNA Reverse Transcription Kit. qPCR analysis was performed using already described Taq Probe [12] and HDV IVT RNA as reference.

### RNA Isolation and qRT-PCR

RNA was isolated using Trizol according to the manufacturer’s instructions. DNA contaminations were removed using DNase I (#4716728001, Roche, Basel, SUI) and cDNA synthesis was performed using the High capacity cDNA Reverse Transcription Kit. qRT-PCRs were carried out on the StepOne Plus qPCR system (Applied Biosystems) using either Fast SYBR Green Master Mix, TaqMan Fast Advanced Master Mix or PowerUp SYBR Green Mastermix depending on the target. 18S rRNA, *IFNB1, IFIT1*, *CXCL10* and RNU2-I were quantified using the respective TaqProbe (Thermo Fisher). HDV replication was quantified using the TaqProbe mentioned above. *GAPDH, ADAR1* and *MOV10* were quantified using respective primers. HDV short sequences were amplified using the respective primers indicating the nucleotide position on the reference HDV genome (Genbank accession number: AJ000558.1) with SYBR Green Mastermix. Alu and LINE-1 qRT-PCR analysis was performed using indicated primers [25, 26]. All primer sequences are listed in Supplementary Table S3.

HDV species quantification was adapted from [27]. Genomic and Antigenomic HDV RNA was detected using the Tag HDV-GS & HDV-AGS primers for reverse transcription with the Superscript III Transcriptase according to manufacturer’s instructions. qPCR analysis was performed using the Tag sequences as forward primers and HDV-GS/AGS reverse with the PowerUp MasterMix. HDAg mRNA was quantified using dT(20) primers for cDNA synthesis with the High capacity cDNA Reverse Transcription Kit and Tag HDAg mRNA forward and reverse primers with the PowerUp MasterMix.
